# Episodic memory and spatial cognition subcomponents differentially relate to medial temporal subregion volumes and p-tau_217_ in old age

**DOI:** 10.64898/2026.12.23.776383

**Authors:** P. Iliopoulos, H. M. Gellersen, B. Rong, L. M. W. Wenke, S. Engler, N. Behrenbruch, B. Schumann-Werner, B. Morgado, J. Wiltfang, H. Esselmann, D. Berron, O. Speck, T. Wolbers, R. M. Cichy, A. Maass, E. Düzel

## Abstract

Episodic memory (EM) and spatial cognition can be decomposed into subcomponent processes. Whether they equally track age-related volume loss of medial temporal lobe (MTL) subregions and Alzheimer’s disease biomarkers is unclear. We performed a within-person deep phenotyping of four component processes comprising EM and spatial navigation and related them to ultra-high-resolution 7T MRI measures of MTL subregions and plasma p-tau_217_ in 162 cognitively unimpaired older adults (69 with MRI, 139 with p-tau_217_) and 56 young adults (with MRI). Hippocampal tail volume was positively associated with the mnemonic discrimination (MD) component of EM independent of p-tau_217_. The visuospatial memory component and cognitive mapping were positively associated with entorhinal cortex (ERC) volume. There was no robust relationship for the associative memory component of EM. None of these associations were significant in young adults. The tail-MD and ERC-visuospatial memory links were stronger with higher education. Higher p-tau_217_ related to lower right ERC volume which in turn mediated an association between p-tau_217_ and poorer visuospatial memory. Thus, EM and spatial cognition subcomponents differentially relate to MTL subregion volumes within the same individual and non-uniformly to p-tau_217_ burden, indicating a need to tailor cognitive measures assessing the transition to early Alzheimer’s disease and its progression.

## 1. Introduction

Our ability to remember distinct episodes, situate information in space and navigate our environment relies on brain circuits ^1–3^, including the medial temporal lobe (MTL) ^3–9^ which is affected during aging and early in the progression of Alzheimer’s disease (AD) ^4,7,10–14^. Because episodic memory and navigation have component processes that are in part anatomically dissociable within the MTL ^1,15^, aging and early AD-related pathology may not impact them uniformly. Here, we investigated how MTL subregion volumes relate to these components and whether such associations are specific to old age or vary with early AD pathology and education. We combined ultra-high-resolution 7T imaging, targeted experimental and neuropsychological tasks (Fig. 1) and blood-based biomarkers of AD pathology.

**Figure 1.**
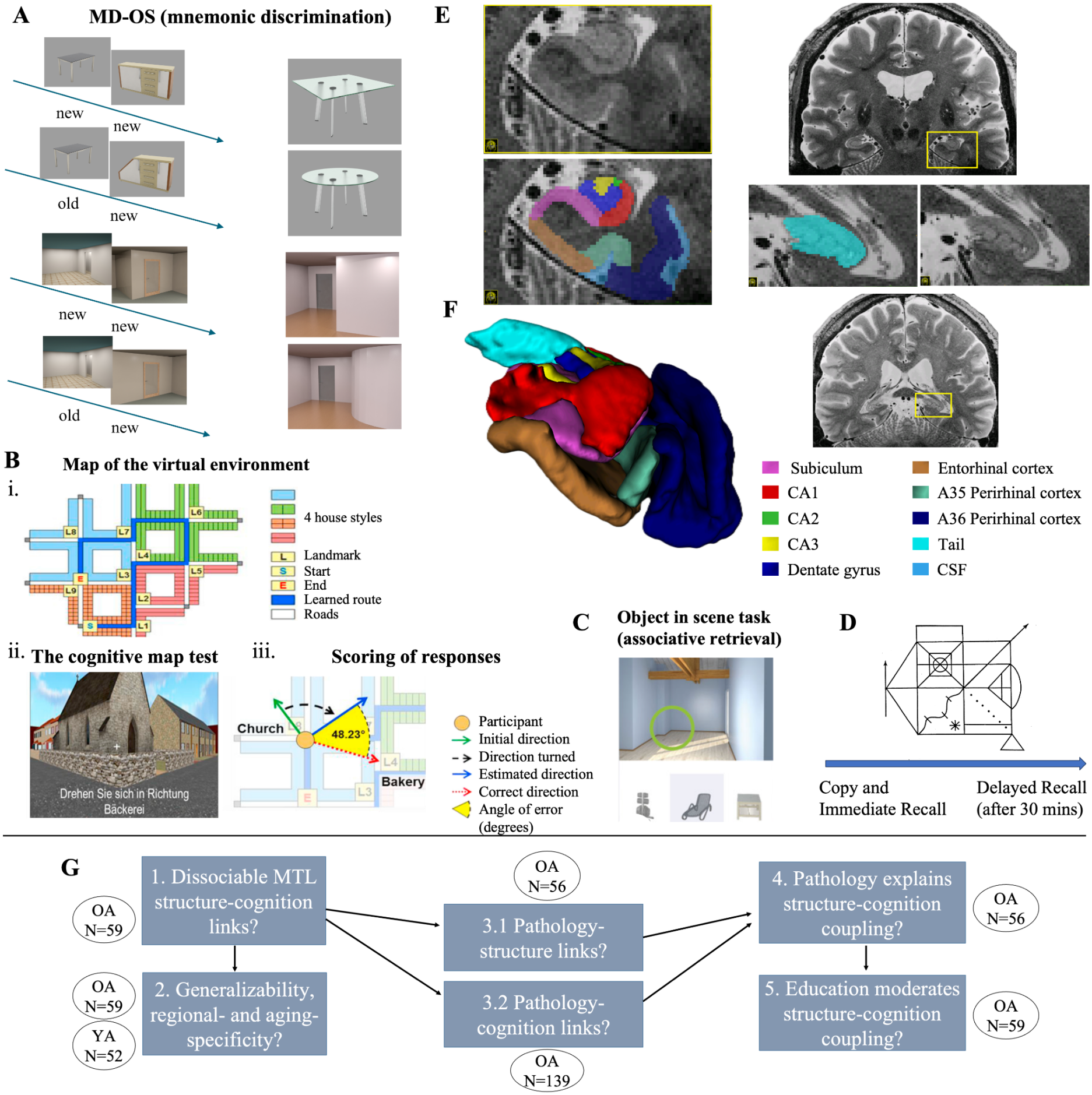
Study design: cognitive tasks, 7T MRI segmentation of the medial temporal lobe (MTL) and analysis framework. **A.** Mnemonic Discrimination Object–Scene task (MD-OS) ^19^. Objects and scenes were shown as novel items, exact repetitions (“old”) or perceptually similar lures (correct response “new”; right, example lure pairs). Performance was quantified as the corrected hit rate (hits − false alarms). **B.** Cognitive mapping task. (i) Participants learned a route (until it was reproduced without error) through a virtual town with nine landmarks (L1–L9). (ii) On each test trial, participants faced one landmark and turned towards a non-visible target landmark (on-screen instruction: “Turn towards the bakery”). (iii) Pointing error was the absolute angle between the estimated (blue) and correct (red dashed) direction; lower values indicate better performance. Adapted from ^21^. **C.** Object in Scene (OiS) task (associative memory retrieval). Subjects encoded location of objects inside a scene; later were tested to correctly identify objects’ location. **D.** Taylor Complex Figure Test: copy, immediate recall after 3 minutes and delayed recall after ∼30 min. **E.** 7T T2-weighted image (0.4 × 0.4 × 1 mm) with Automated Segmentation of Hippocampal Subfields (ASHS) labels overlaid; yellow boxes mark the enlarged region; sagittal views show the hippocampal tail. **F.** 3D rendering of segmented MTL subregions from a representative participant. Analyses focused on the entorhinal cortex, subiculum, CA1, CA3, dentate gyrus and hippocampal tail; CA2 and BA35/BA36 are shown for completeness of the segmentation. **G.** Analysis framework. (1) We tested for dissociable structure–cognition associations in older adults (OA); (2) we assessed whether these associations generalized, and whether they were region-specific and aging-specific using young adults (YA) as a comparison; (3) we related plasma p-tau_217_ to MTL structure (3.1) and to cognition (3.2); (4) we tested whether plasma p-tau_217_ accounted for the structure–cognition coupling, and (5) whether education moderated it. Ovals give the sample for each step: OA with 7T MRI (N = 59), YA (N = 52) and the larger OA cohort with plasma p-tau_217_ (N = 139). CA, cornu ammonis; CSF, cerebrospinal fluid.

Core components of episodic memory and spatial navigation include mnemonic discrimination (MD), associative memory, visuospatial memory and cognitive mapping. MD refers to distinguishing between similar memories ^15–19^, and associative memory entails binding elements of an experience so that an event can be retrieved from a cue ^15^. Visuospatial memory refers to remembering visual elements and their spatial arrangement ^20^, whereas cognitive mapping refers to the formation of flexible representations of an environment that can be accessed from any perspective ^1,2,21–23^ (Fig. 1A-D).

Within the MTL, the dentate gyrus (DG) subfield has been closely linked to MD and pattern separation, the neural process that makes similar inputs distinct ^16,24–26^. The entorhinal cortex (ERC) is central to both memory and spatial navigation ^22,27–29^, containing functional pathways for spatial and object-level information ^30,31^ that project along the hippocampal long axis ^8,32,33^. Although these subregions operate within an interconnected circuit — with the ERC supplying key inputs for episodic memory ^15,30,31^ and CA3 also contributing to differentiating spatial context ^34^ — their computational specialization suggests differential contributions across component processes. Thus, given its role in spatial and grid-like coding ^22,23,27,35^, we expected ERC volume to relate most strongly to cognitive mapping and visuospatial memory; DG volume to MD; and CA3 volume to associative memory, given its role in pattern completion, the cue-driven retrieval of complete memories ^36–40^.

Along the hippocampal long axis, the posterior hippocampus has been closely linked to episodic memory and MD ^8,9,41^ and to spatial navigation ^1,3,42^. However, despite its distinct structural and functional connectivity profile ^43–45^, the hippocampal tail itself is frequently omitted or pooled with the hippocampal body ^6,9^, leaving its contribution to these functions, aging and AD biomarkers unresolved. Prior frameworks propose a posterior hippocampal specialization for fine-grained representations and pattern separation ^8,9^; we thus hypothesized that tail volume alongside the DG would be preferentially associated with MD rather than cognitive mapping.

These structure-cognition links may be specific to old age and early AD pathology ^46–49^ or may, instead, reflect lifelong individual differences already present in youth ^50,51^. We therefore tested age specificity by comparing older adults with young adults who completed the same tasks and 7T MRI protocol.

AD pathology includes the accumulation of aggregated amyloid-β and phosphorylated tau-fibrils, which often begin many years before cognitive decline ^10,22,35,52,53^. This preclinical stage can now be detected with plasma biomarkers, particularly p-tau_217_ which is correlated with amyloid-plaque burden and likely reflects tau-hyperphosphorylation associated with amyloid pathology ^54–57^. The ERC is an early locus of AD pathology and atrophy ^10,12,13,35,57–60^, from which neurofibrillary tangles may spread to the hippocampus ^32^. We thus asked whether MTL structure–cognition associations in cognitively unimpaired older adults track early AD pathology, indexed by plasma p-tau_217_, or reflect aging independently of it. Because ERC structure ^61–63^ and AD-related pathology can differ between hemispheres ^64–67^, we examined left and right ERC separately.

Some older adults show little cognitive decline despite brain aging and pathology (“reserve”) ^15,46–48^. Reserve proxies such as education are classically hypothesized to preserve cognition despite atrophy and pathology ^15,46–48,68^ but some studies do not support this view ^69,70^. We therefore included education as a moderator in our subregion- and component-specific analyses.

Delineating the structural correlates of the distinct cognitive components in aging could help to develop cognitive signatures for early AD ^15,17,22,71^ and to identify cognitive processes and brain regions as targets for interventions to mitigate cognitive decline ^15^. Our within-person deep-phenotyping approach is a departure from previous studies that have examined these components either separately across individuals or relied on neuropsychological tests that are not clearly relatable to the circuitry of EM and spatial cognition. Here we examined six key MTL subregions — the DG, CA3, CA1 and subiculum in the hippocampal head–body, the hippocampal tail and the ERC — segmented on ultra-high-resolution 7T MRI with a validated protocol ^5,6^. We acquired T2-weighted scans at 0.4 × 0.4 × 1 mm resolution (0.16 mm³ voxels), roughly six-fold smaller than the 1 mm³ voxels of standard T1-weighted scans. This high spatial resolution enables precise identification of the anatomical landmarks delineating these small subregions, minimizing the risk of obscuring subregion-specific associations through spatial averaging—particularly important given their substantial inter-individual anatomical variability ^72–75^ (Fig. 1E-F).

We found that hippocampal tail volume was positively related to MD, whereas ERC volume related to visuospatial memory and cognitive mapping in older adults. Higher plasma p-tau_217_ was associated with lower right ERC volume and poorer visuospatial memory but did not account for the tail–MD association. Our findings identify anatomically separable MTL correlates of cognitive heterogeneity in aging with distinct links to plasma p-tau_217_, indicating that episodic memory and navigation components are not interchangeable proxies for assessing MTL aging and the transition to preclinical AD.

## 2. Results

We studied 162 cognitively unimpaired older adults (OA; 60–79 years; Table 1) who completed four tasks targeting distinct component processes: mnemonic discrimination (MD; Fig. 1A), cognitive mapping (Fig. 1B), associative retrieval (object-in-scene task; Fig. 1C) and visuospatial memory (Taylor complex figure recall; Fig. 1D). The four task scores were at most moderately intercorrelated (|r| = .18–.52; Fig. S1, Table S1), indicating distinct facets of memory and spatial cognition. In 59 of these OA with quality-controlled 7T T2-weighted MRI, we segmented six MTL subregions — CA1, CA3, DG, subiculum, hippocampal tail and ERC (Fig. 1E, F). Additionally, 52 young adults (YA) completed the same tasks and 7T MRI protocol. Furthermore, plasma p-tau_217_ was available for 139 OA (up to 138 per cognitive task; 56 also with 7T MRI; Table 1).

**Table 1.** Total sample and subgroups’ demographics after MRI quality control exclusions.

|  | **OA** | **OA p-tau<sub>217</sub>** | **OA MRI** | **YA MRI** |
|---|---|---|---|---|
| N | 162 | 139 | 59 | 52 |
| Age, mean ± SD | 68 ± 4.2 | 67.8 ± 4.1 | 67.1 ± 3.8 | 25.7 ± 3 |
| Age range | 60-79 | 60 - 79 | 60 - 78 | 19 - 33 |
| MMSE, mean ± SD | 28.8 ± 1.2 | 28.8 ± 1.2 | 28.8 ± 1.4 | - |
| Education (yrs) ± SD | 16.1 ± 2.2 | 16 ± 2.2 | 15.7 ± 2.5 | 17.7 ± 2.2 |
| Sex (% female) | 54.9 % | 55.4 % | 57.6 % | 42.3 % |
| **Cognition** |  |  |  |  |
| MD (CHR) | 27.04 ± 11.9<br>(n = 154) | 27.12 ± 11.85<br>(n = 131) | 26.88 ± 12.99<br>(n = 57) | 29.69 ± 19.37<br>(n = 52) |
| MD-O (CHR) | 28.77 ± 15.15<br>(n = 154) | 29.41 ± 15<br>(n = 131) | 30.71 ± 16.02<br>(n = 57) | 30.39 ± 20.2<br>(n = 52) |
| MD-S (CHR) | 25.24 ± 14.98<br>(n = 154) | 24.79 ± 14.6<br>(n = 131) | 23.07 ± 15.86<br>(n = 57) | 28.71 ± 24.2<br>(n = 52) |
| Cognitive Mapping (error) | 51.58 ± 18.36<br>(n = 151) | 50.87 ± 18.59<br>(n = 129) | 51.15 ± 18.93<br>(n = 57) | 31.07 ± 23.53<br>(n = 51) |
| Visuospatial Memory | 21.88 ± 5.85<br>(n = 160) | 22.08 ± 5.82<br>(n = 138) | 21.53 ± 5.22<br>(n = 58) | 29.2 ± 4.39<br>(n = 50) |
| Associative Retrieval (% correct) | 56.27 ± 11.84<br>(n = 153) | 56.28 ± 12.07<br>(n = 132) | 56.56 ± 11.62<br>(n = 55) | 66.75 ± 14.07<br>(n = 51) |

Subgroups were defined by data availability. Older adults (OA): includes the full sample. p-tau<sub>217</sub>**,** MRI: refer to a subset of participants which have plasma p-tau<sub>217</sub> and 7T structural MRI (after quality control exclusions) data, respectively. Young adults (YA): refers to healthy young adults with 7T MRI data (after quality control exclusions). Values are mean ± SD (standard deviation); cognitive measures additionally report the subset *n* with available data. MMSE was administered only to older adults. MD = mnemonic discrimination task performance across both categories, MD-O = MD for objects, MD-S = MD for scenes, CHR = corrected hit rate (hits minus false alarms). Cognitive mapping (angle error: higher means worse performance). MMSE = Mini-Mental State Examination.

To examine how gray matter volume in these six MTL subregions relates to each cognitive subcomponent, we fitted independent robust regression models predicting behavioral performance from regional volume, adjusting for age, sex, education and total intracranial volume (TIV). False discovery rate (FDR) correction was applied across subregions within each component (Table 2). Regions with at least one association surviving FDR correction were carried forward, together with all of their nominally significant associations (*p* < .05 uncorrected), to the follow-up analyses in our analytical framework (Fig. 1G). These analyses included testing specificity along the hippocampal long axis, assessing out-of-sample generalization and aging specificity in comparison with YA; examining plasma p-tau_217_ associations with regional structure and cognition, and testing whether p-tau_217_ accounted for the structure–cognition coupling; and lastly assessing moderation by education.

**Table 2.**
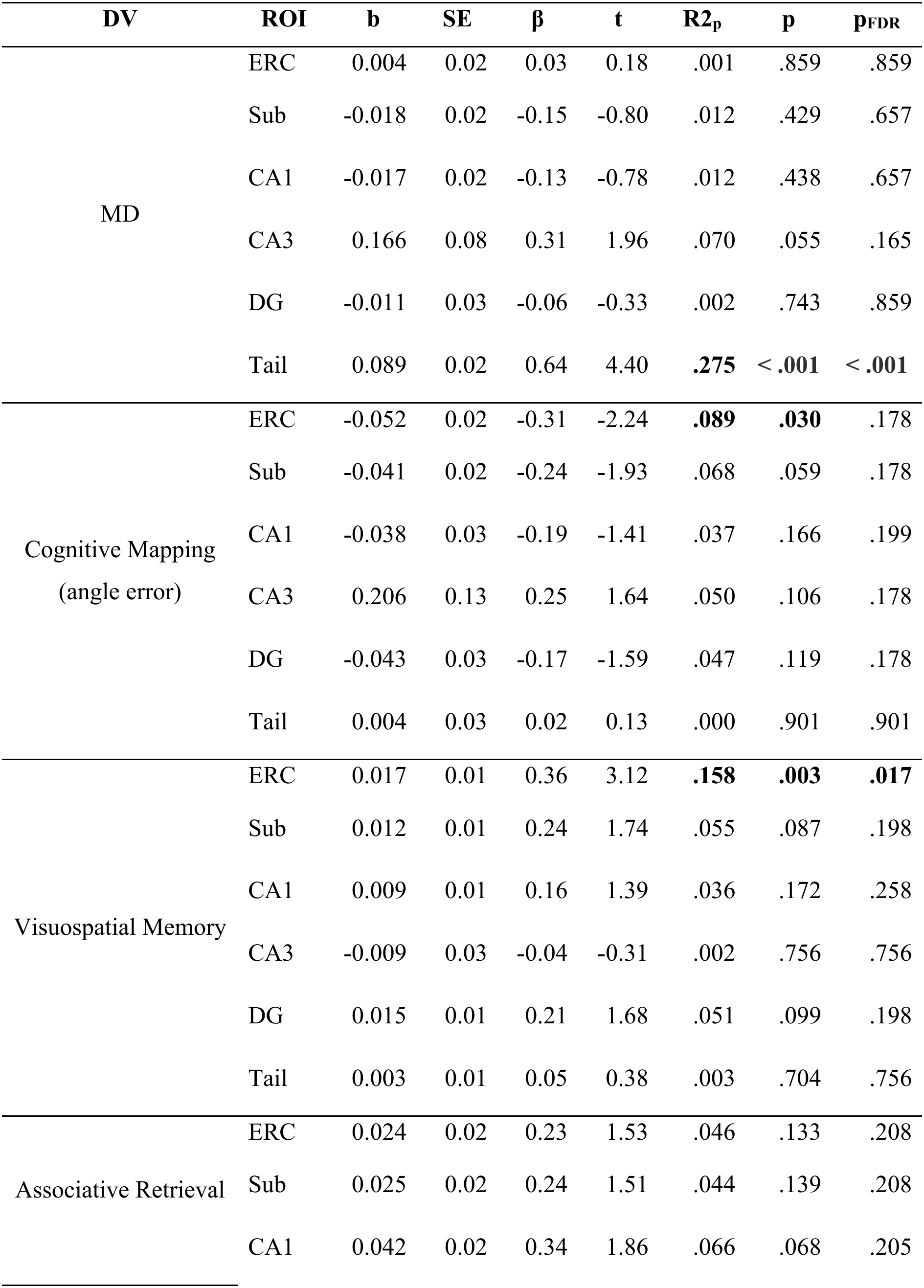
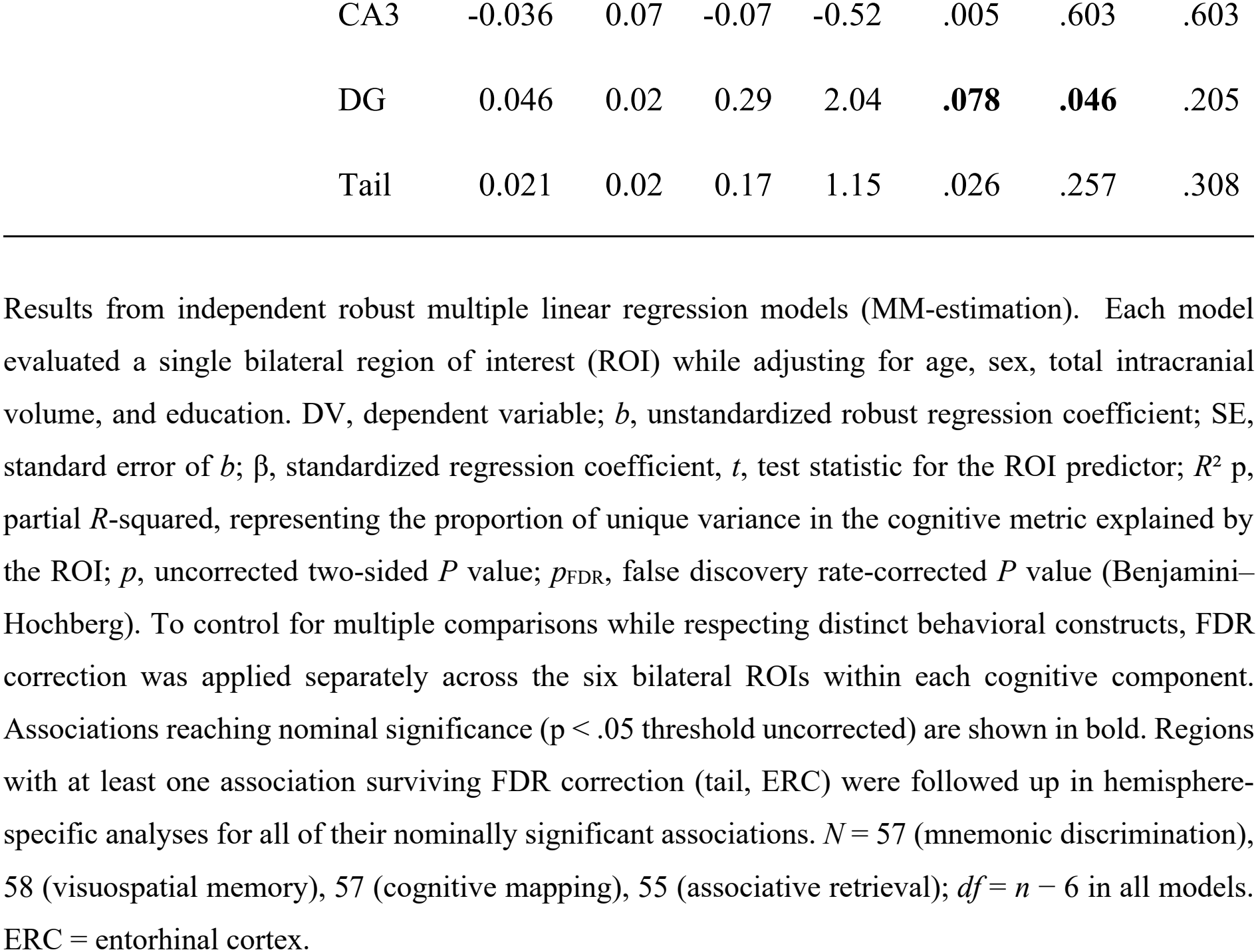
Associations between medial temporal lobe subregion volumes and component-specific cognitive performance.

| **DV** | **ROI** | **b** | **SE** | **β** | **t** | **R2<sub>p</sub>** | **p** | **p<sub>FDR</sub>** |
|---|---|---|---|---|---|---|---|---|
| MD | ERC | 0.004 | 0.02 | 0.03 | 0.18 | .001 | .859 | .859 |
|  | Sub | -0.018 | 0.02 | -0.15 | -0.80 | .012 | .429 | .657 |
|  | CA1 | -0.017 | 0.02 | -0.13 | -0.78 | .012 | .438 | .657 |
|  | CA3 | 0.166 | 0.08 | 0.31 | 1.96 | .070 | .055 | .165 |
|  | DG | -0.011 | 0.03 | -0.06 | -0.33 | .002 | .743 | .859 |
|  | Tail | 0.089 | 0.02 | 0.64 | 4.40 | **.275** | **< .001** | **< .001** |
| Cognitive Mapping (angle error) | ERC | -0.052 | 0.02 | -0.31 | -2.24 | **.089** | **.030** | .178 |
|  | Sub | -0.041 | 0.02 | -0.24 | -1.93 | .068 | .059 | .178 |
|  | CA1 | -0.038 | 0.03 | -0.19 | -1.41 | .037 | .166 | .199 |
|  | CA3 | 0.206 | 0.13 | 0.25 | 1.64 | .050 | .106 | .178 |
|  | DG | -0.043 | 0.03 | -0.17 | -1.59 | .047 | .119 | .178 |
|  | Tail | 0.004 | 0.03 | 0.02 | 0.13 | .000 | .901 | .901 |
| Visuospatial Memory | ERC | 0.017 | 0.01 | 0.36 | 3.12 | **.158** | **.003** | **.017** |
|  | Sub | 0.012 | 0.01 | 0.24 | 1.74 | .055 | .087 | .198 |
|  | CA1 | 0.009 | 0.01 | 0.16 | 1.39 | .036 | .172 | .258 |
|  | CA3 | -0.009 | 0.03 | -0.04 | -0.31 | .002 | .756 | .756 |
|  | DG | 0.015 | 0.01 | 0.21 | 1.68 | .051 | .099 | .198 |
|  | Tail | 0.003 | 0.01 | 0.05 | 0.38 | .003 | .704 | .756 |
| Associative Retrieval | ERC | 0.024 | 0.02 | 0.23 | 1.53 | .046 | .133 | .208 |
|  | Sub | 0.025 | 0.02 | 0.24 | 1.51 | .044 | .139 | .208 |
|  | CA1 | 0.042 | 0.02 | 0.34 | 1.86 | .066 | .068 | .205 |
|  | CA3 | -0.036 | 0.07 | -0.07 | -0.52 | .005 | .603 | .603 |
|  | DG | 0.046 | 0.02 | 0.29 | 2.04 | **.078** | **.046** | .205 |
|  | Tail | 0.021 | 0.02 | 0.17 | 1.15 | .026 | .257 | .308 |

Results from independent robust multiple linear regression models (MM-estimation). Each model evaluated a single bilateral region of interest (ROI) while adjusting for age, sex, total intracranial volume, and education. DV, dependent variable; *b*, unstandardized robust regression coefficient; SE, standard error of *b*; β, standardized regression coefficient, *t*, test statistic for the ROI predictor; *R*² p, partial *R*-squared, representing the proportion of unique variance in the cognitive metric explained by the ROI; *p*, uncorrected two-sided *P* value; *p*<sub>FDR</sub>, false discovery rate-corrected *P* value (Benjamini–Hochberg). To control for multiple comparisons while respecting distinct behavioral constructs, FDR correction was applied separately across the six bilateral ROIs within each cognitive component. Associations reaching nominal significance (p < .05 threshold uncorrected) are shown in bold. Regions with at least one association surviving FDR correction (tail, ERC) were followed up in hemisphere-specific analyses for all of their nominally significant associations. *N* = 57 (mnemonic discrimination), 58 (visuospatial memory), 57 (cognitive mapping), 55 (associative retrieval); *df* = *n* − 6 in all models. ERC = entorhinal cortex.

### 2.1 Ultra-high-resolution MTL anatomy reveals component-specific structure-cognition relationships in older adults

We first asked whether dissociable MTL structure–cognition relationships are present in older adults, across cognitive tasks spanning MD, cognitive mapping, visuospatial memory and associative retrieval. We tested this in three steps: separate robust regressions for each subregion and measure (Table 2; Fig. 2), a dominance analysis in which all subregions compete (Fig. 3A–D), and a direct comparison of tail and ERC profiles across components (Fig. 3E,F).

**Figure 2.**
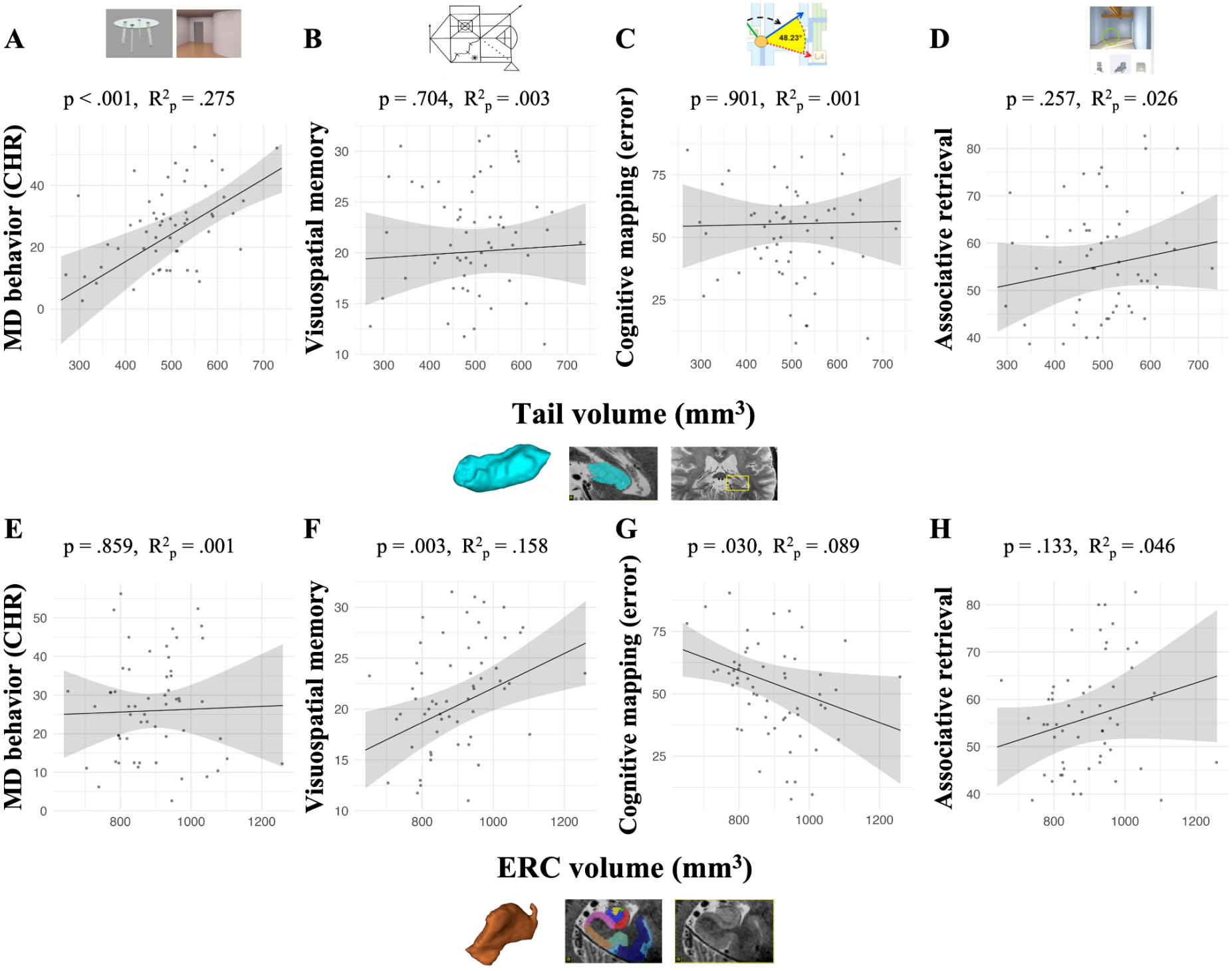
Tail volume is associated with mnemonic discrimination, whereas ERC volume with visuospatial memory and cognitive mapping. Robust (MM-estimator) regression models relating regional volume to behavioral performance, adjusted for age, sex, total intracranial volume, and education. Cognitive tasks are shown by column: **A,E,** Mnemonic discrimination (MD). **B,F,** Visuospatial memory. **C,G,** Cognitive mapping performance (angle error). **D,H,** Associative retrieval (% correct). Each column shows associations with tail (top row; a–d) and entorhinal cortex (ERC; bottom row; e–h) volume. Points represent individual participants, lines indicate model-implied regression estimates and shaded bands denote 95% confidence intervals. The uncorrected two-sided *p*-values and partial *R*² are shown above each panel; FDR-corrected values are reported in Table 2. The ERC–cognitive mapping association (**G**) was significant at the uncorrected level but did not survive FDR correction. Representative tail and ERC segmentations are shown below the corresponding rows; icons above the panels depict the corresponding behavioral task. N = 57 (**A,E**), 58 (**B,F**), 57 (**C,G**), 55 (**D,H**). CHR, corrected hit rate; MD, mnemonic discrimination; ERC, entorhinal cortex.

**Figure 3.**
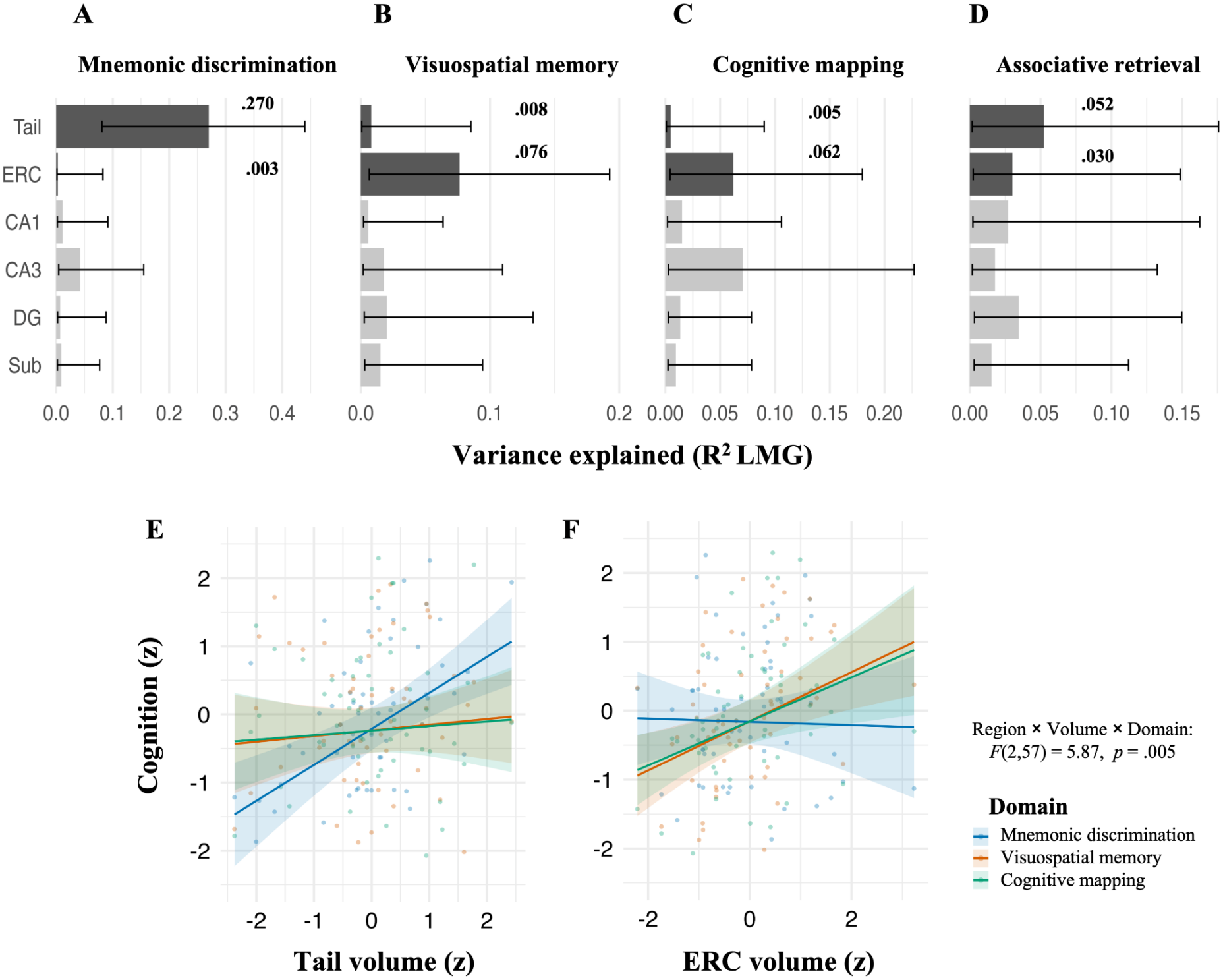
Relative importance of medial temporal lobe regions and cognitive profiles of hippocampal tail and entorhinal cortex in older adults. **A–D**: Descriptive post hoc dominance analysis (Lindeman–Merenda–Gold, LMG) of six bilateral medial temporal lobe volumes (hippocampal tail, ERC, CA1, CA3, DG, Sub) for mnemonic discrimination (**A**; corrected hit rate; *n* = 57), visuospatial memory (**B**; *n* = 58), cognitive mapping (**C**; angle error; *n* = 57) and associative retrieval (**D**; object-in-scene, % correct; *n* = 55). Age, sex, years of education and total intracranial volume were entered first in every model; bars show each region’s share of the remaining explained variance (R²_LMG_; non-negative and unsigned). Error bars, 95% bootstrap percentile confidence intervals (5000 resamples); because weights cannot be negative, intervals do not test difference from zero. Dark bars mark the tail and ERC, the regions associated with cognition in the primary analyses (Table 2), with their R²_LMG_ values printed. Total variance explained by all six regions beyond covariates: **A**, 0.34; **B**, 0.14; **C**, 0.18; **D**, 0.18. Note that *x*-axis scales differ between panels; values for all regions are given in Table S3. **E**,**F**, Post hoc follow-up comparing the cognitive profiles of hippocampal tail (**E**) and ERC (**F**) volume across mnemonic discrimination, visuospatial memory and cognitive mapping (z-scored; cognitive mapping sign-reversed so that higher values indicate better performance). Lines, fitted values from region-specific volume × component models adjusted for the same covariates (continuous covariates at their means, sex at the reference level); shading, 95% confidence intervals from participant-clustered standard errors; points, observed scores (n = 57–58 per component, as in A–C). The statistic shown is the region × volume × component interaction from a joint model across both regions (Wald *F* test, participant-clustered standard errors); follow-up contrasts are reported in Tables S4 and 5. CA, cornu ammonis; DG, dentate gyrus; ERC, entorhinal cortex; Sub, subiculum.

#### 2.1.1 Hippocampal tail volume is positively associated with mnemonic discrimination

Of the six MTL subregions, only the tail significantly predicted MD performance (partial *R*² = .275, *p*_FDR_ < .001; Fig. 2A; Table 2; for DG and CA3, see Fig. S2). This association held for objects (partial *R*² = .215, *p* < .001; Fig. S3A) and scenes (partial *R*² = .272, *p* < .001; Fig. S3B), consistent with a stimulus-general contribution. Modelled separately, both right and left tail volume were associated with MD (right: partial R² = .542; left: partial R² = .259; both p < .001; Fig. S4A,B); modelled jointly, the association was carried by the right tail, and the hemispheres differed significantly (Table S2). Thus, among the six subregions, MD was positively associated only with tail volume, for both stimulus types.

#### 2.1.2 Entorhinal cortex volume is associated with visuospatial recall and cognitive mapping

Greater bilateral ERC volume was associated with better visuospatial memory (Taylor Complex Figure recall; partial *R²* = .158, *p* = .003, *p_FDR_* = .017; Fig. 2F) and showed a nominally significant positive association with performance in the cognitive mapping navigation task (lower angle error; partial *R²* = .089, p = .030, p_FDR_ = .178; Fig. 2G), but was not associated with MD or associative retrieval (Table 2).

Hemisphere-specific follow-up analyses showed that visuospatial memory was associated with both right and left ERC volume (right: partial *R*² = .115, *p* = .012; left: partial *R*² = .082, *p* = .036; Fig. S4C,D), whereas cognitive mapping was associated with left (partial *R*² = .156, *p* = .003) but not right ERC volume (*p* = .233; Fig. S4E,F). In models including both hemispheres, left ERC volume remained associated with cognitive mapping (*β* = −0.36, *p* = .006), whereas for visuospatial memory the right ERC coefficient was numerically larger than the left (*β* = 0.32 vs. 0.10) but neither was independently significant (right: *p* = .067; left: *p* = .395). Formal tests of hemispheric differences were not significant for either component (cognitive mapping: *p* = .110; visuospatial memory: *p* = .394; Table S2). Thus, ERC volume was associated with visuospatial memory and cognitive mapping, with graded hemispheric patterns.

#### 2.1.3. Regions compete: hippocampal tail and entorhinal cortex volumes show dissociable cognitive profiles

To assess each region’s contribution when all MTL regions compete within a single model, we performed a descriptive relative importance (dominance) analysis using the Lindeman–Merenda–Gold (LMG) method (Fig. 3A–D; Table S3). We then tested whether the tail and ERC profiles are statistically dissociable, using a region × volume × cognitive component interaction across MD, visuospatial memory and cognitive mapping (Fig. 3E,F).

Tail volume accounted for the largest share of variance in MD performance (*R*²_LMG_ = 0.27), with all other regions contributing little. For visuospatial memory, ERC showed the largest contribution (*R*²_LMG_ = 0.08). For cognitive mapping, ERC (*R*²_LMG_ = 0.06) and CA3 (*R*²_LMG_ = 0.07) showed comparable contributions. Associative retrieval showed a distributed pattern, with several regions making comparably small contributions. Confidence intervals overlapped with those of competing regions, except for MD, indicating graded contributions of the different MTL subregions.

Focusing on the tail and ERC profiles, the region × volume × cognitive component interaction was significant (Wald *F*(2,57) = 5.87, *p* = .005; Fig. 3E,F; Table S4): the difference in volume-behavior slopes between MD and the spatial components was larger for the tail than for the ERC (MD vs. visuospatial memory: Δ*β* = 0.82, *p*_FDR_ = .006; MD vs. cognitive mapping: Δ*β* = 0.80, *p*_FDR_ = .006). Within single cognitive components, the regions differed significantly only for MD (Δ*β* = 0.56, *p* = .004; Table S4); the dissociation instead reflected opposite profiles within regions: tail volume was more strongly associated with MD than with visuospatial memory or cognitive mapping (*p*_FDR_ = .039 for both), whereas ERC volume was more strongly associated with visuospatial memory and cognitive mapping than with MD (*p*_FDR_ = .022 and .034; Table S5).

Together, these analyses support dissociable cognition-volume association profiles for the tail and ERC: a dominant tail contribution to MD, and an entorhinal contribution to visuospatial memory and cognitive mapping. The tail and ERC, as the only regions with associations surviving FDR correction, were carried forward to the follow-up analyses.

### 2.2 Structure-cognition mapping: generalizable and specific along the anterior-posterior hippocampal axis and age group

We next assessed the specificity and robustness of these associations in three complementary analyses: whether the tail–MD association was specific to the tail along the hippocampal long axis (anatomical specificity; Fig. 4A), whether the associations generalized to participants not used to fit the models (out-of-sample generalization; Table S7), and were specific to old age (Fig. 4B–F).

**Figure 4.**
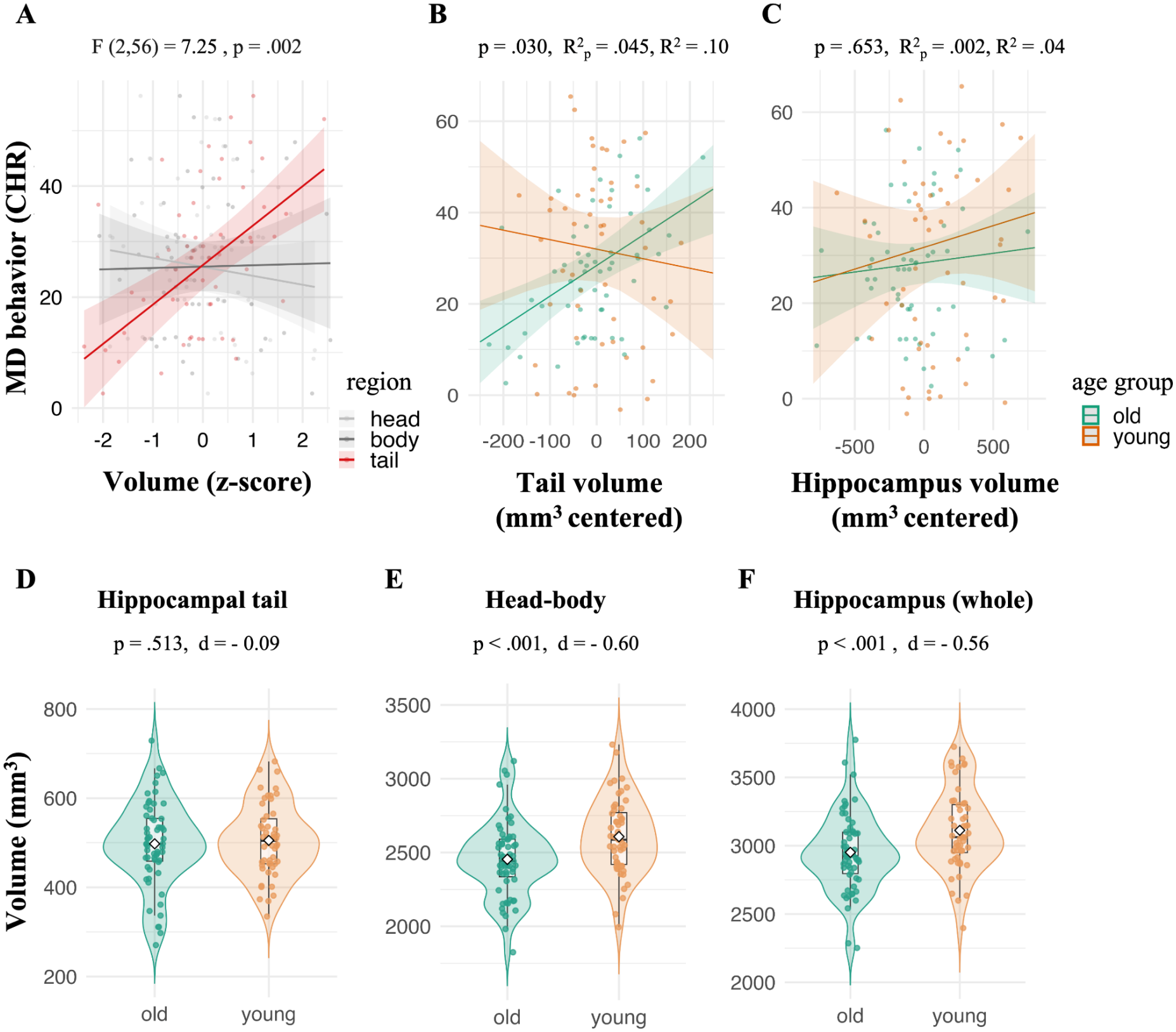
The hippocampal volume–MD association is age-specific and region-specific along the anterior-posterior axis. **A**, Model-implied associations between *z*-scored hippocampal head, body, and tail volume and mnemonic discrimination (MD; corrected hit rate, CHR) in older adults (*n* = 57; adjusted for age, sex, total intracranial volume [TIV], and education), with the cluster-robust Wald test of the region × volume interaction shown above (contrasts in Table S6). **B,C,** Robust linear regressions (MM-estimator) of MD on age group (older, *n* = 57; young, *n* = 52) × grand-mean-centered tail (**B**) or whole-hippocampal (**C**) volume, showing interaction *p*, partial *R*² (*R*²ₚ), and model *R*². **D–F,** Older (*n* = 59) versus young (*n* = 52) volumes for tail (**D**), head–body (**E**), and whole hippocampus (**F**) from robust linear models, showing *p* and unadjusted Cohen’s *d* (older minus young). In **A–C**, lines show model fits, shading 95% confidence intervals, and points individual observations (**A**) or participants (**B,C**). In **D–F**, points show participants, violins distributions, diamonds means, and box plots medians (center line), interquartile ranges (IQR; box), and whiskers (1.5× IQR). Age-group models (**B–F**) were adjusted for sex and TIV; all *p*-values are two-sided and uncorrected. CHR, corrected hit rate; MD, mnemonic discrimination.

#### 2.2.1 The hippocampal structure–MD association is specific to tail along the long axis

Because the tail is a segment of the hippocampal long axis, its association with MD could simply reflect overall hippocampal volume. Long-axis accounts propose that the posterior hippocampus supports fine-grained representations ^9^, predicting a stronger association for the tail than for the body and head, which we tested by comparing the three slopes within one model. The association of regional volume with MD differed along the long axis (region x volume interaction: Wald *F*(2,56) = 7.25, *P* = .002; Fig. 4A): the tail–MD slope was stronger than those of the head (Δ*β* = 0.67, *P*_FDR_ = .002) and body (Δ*β* = 0.53, *p*_FDR_ = .013), which did not differ from each other (*p*_FDR_ = .452; Table S6). Tail volume was also largely independent of head (correlation: *r* = .003) and body volume (*r* = .23), indicating that the tail carries structural variance distinct from the rest of the hippocampus. In summary, the association between hippocampal volume and MD was specific to the tail (Fig. S2).

#### 2.2.2 Tail and ERC associations generalize to held-out data

Because associations estimated and tested in the same participants can overfit in modest samples, we used leave-one-out cross-validation ^76^ in older adults, comparing the out-of-sample variance explained (R²_pred_) by covariate-only models with that of models adding regional volume. Adding tail volume improved out-of-sample prediction of MD (ΔR²_pred_ = 0.29), whereas whole-hippocampus and head–body volumes did not. Bilateral ERC volume improved prediction of visuospatial memory (ΔR²_pred_ = 0.08) and, more modestly, cognitive mapping (ΔR²_pred_ = 0.04; left ERC: 0.09, right: −0.02). Neither region improved prediction of the other’s components (tail for visuospatial memory and cognitive mapping; ERC for MD; Table S7). Thus, the associations generalized to held-out participants, most strongly for tail–MD, and retained their component specificity.

#### 2.2.3 The association between hippocampal structure and MD emerges in old age

Associations observed in older adults could reflect individual differences present throughout adulthood or relationships that emerge in old age. To distinguish between these possibilities, we tested the same associations in young adults and modeled age group × volume interactions in the combined sample. In young adults (*n* = 50–52 per task), none of the three primary tail and ERC structure–cognition associations reached significance (all *p* ≥ .073; Fig. S5). In the combined sample (*n* = 109), a significant age group × tail volume interaction predicted MD (*b* = −0.088, *t* = −2.20, partial *R*² = .045, *p* = .030; Fig. 4B), reflecting a positive association in older (*p* < .001) but not young adults. This was localized to the tail: the whole-hippocampus interaction was non-significant (partial *R*² = .002, *p* = .653; Fig. 4C). Age group × bilateral ERC interactions were non-significant for visuospatial memory and cognitive mapping (*n* = 108; both *p* ≥ .549; unilateral ERC: both *p* ≥ .333). Notably, tail volume (*d* = −0.09, *p* = .513) and bilateral, right, and left ERC volume (all *p* ≥ .148; Fig. S6) did not differ between age groups despite marked differences in the whole hippocampus (*d* = −0.56) and head–body (*d* = −0.60, both *p* < .001; Fig. 4D–F). Thus, the behavioral relevance of structural variation in the tail was specific to old age, even without detectable mean tail volume loss.

### 2.3 MTL structure, cognition and early Alzheimer’s pathology

To test whether these structure–cognition associations reflect early AD pathology or aging independently of it, we proceeded in three steps: we related plasma p-tau_217_ to tail and ERC volume (Fig. 5A–C) and to cognition (Fig. 5D,E), and then tested whether it accounted for the structure–cognition associations (Fig. 5F).

**Figure 5.**
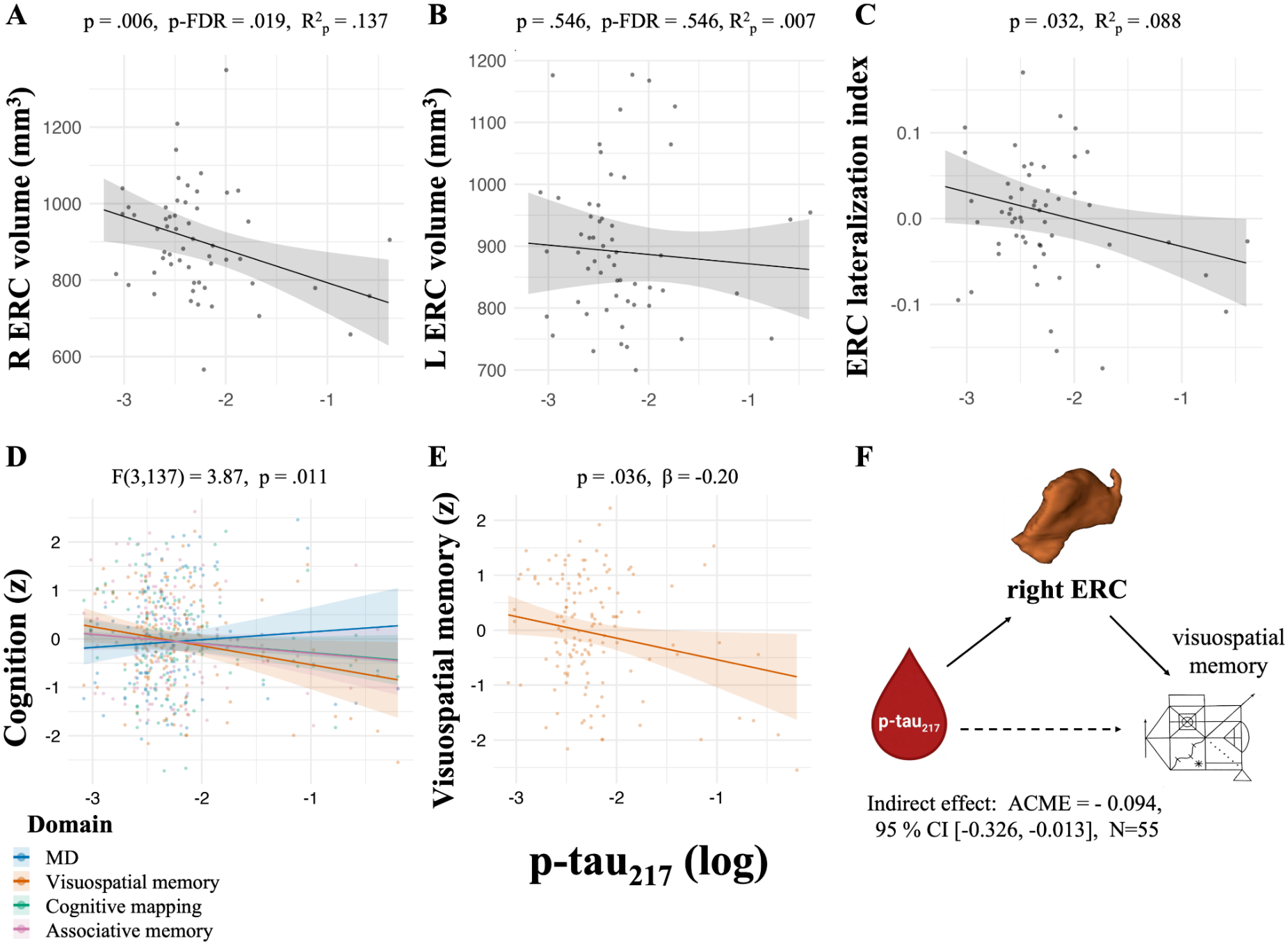
Plasma p-tau_217_ is associated with right ERC volume and visuospatial memory, with right ERC volume mediating the p-tau_217_–memory link. **A-C:** Robust linear regression of right **(A)** and left **(B)** ERC volume and the ERC volume lateralization index, LI = (R − L)/(R + L) **(C)**, on log plasma p-tau_217_, adjusted for age, sex, and total intracranial volume (TIV) (*n* = 56). *P*-FDR in A and B is corrected across the left ERC, right ERC and tail. **D**: Cognitive performance (*z*-scored within component) modeled with a p-tau_217_ × component interaction, adjusted for age, sex and years of education, using linear regression with participant-clustered standard errors (*n* = 138); the cluster-robust Wald test of the interaction is shown (contrasts in Table S9). **E:** Visuospatial memory (Taylor Complex Figure recall) slope estimated from the model in **D**, shown with individual visuospatial observations; *β* is the standardized slope (*SD* of memory per *SD* of log p-tau_217_) with its cluster-robust *P* value. In **A-E**, points are individual participants (observations in **D**), lines are model-predicted associations and bands are 95% confidence intervals; *P* values, β and partial R² (R²p) refer to the p-tau_217_ term. **F**: Mediation model with right ERC volume as mediator (*n* = 55 with complete 7T, plasma and memory data), adjusted for age, sex, TIV and years of education. The indirect effect (average causal mediation effect, ACME) is standardized (*SD* of memory per *SD* of log p-tau_217_), with a 95% bias-corrected and accelerated bootstrap CI (20,000 resamples). The dashed arrow denotes the direct effect; direct and total effects were not significant (Table S10). Arrows show the hypothesized model and do not imply causal or temporal order. All tests were two-sided. ERC, entorhinal cortex; R, right; L, left; MD, mnemonic discrimination.

#### 2.3.1 P-tau_217_ burden is associated with lower right entorhinal volume

Given reported hemispheric asymmetries in ERC structure ^61–63^ and neurodegeneration ^64–66^ and the hemispheric structure-cognition pattern observed (Fig. S4, Table S2), left and right ERC were examined separately in relation to p-tau_217_ levels. Robust regression models were fitted with volume as outcome and log-transformed plasma p-tau_217_ as predictor, adjusting for age, sex, and TIV, with FDR correction across the three regions (left and right ERC, tail).

Higher p-tau_217_ was associated with smaller right ERC volume (*p*_FDR_ = .019, partial R² = .137; Fig. 5A) but not left ERC (*p*_FDR_ = .546; Fig. 5B) or tail volume (*p*_FDR_ = .546; Table S8). A composite AT biomarker index (1/Aβ_42/40_ × p-tau_217_) yielded the same right-lateralized pattern (Fig. S7C-D; Table S8), whereas the association with bilateral ERC volume was weaker, consistent with dilution by the left ERC (Fig. S7A-B). Because p-tau_217_ was associated with right but not left ERC volume, we tested lateralization directly using a normalized ERC lateralization index, LI = (R − L)/(R + L). Higher p-tau_217_ predicted a lower LI (*p* = .032, partial R² = .088; Fig. 5C), indicating that right ERC volume was lower relative to left at higher p-tau_217_ burden. No comparable effect was observed for tail lateralization (*p* = .235). Together, these results point to a right-weighted p-tau_217_–ERC association in cognitively unimpaired older adults.

#### 2.3.2 Higher p-tau_217_ is associated with poorer visuospatial memory

We next asked whether plasma p-tau_217_ relates differentially to cognitive components in the larger sample with available biomarker and cognitive data (*n* = 129–138 per component). We modeled *z*-scored performance with a p-tau_217_ × component interaction adjusted for age, sex and years of education, with participant-clustered standard errors. The interaction was significant (*F*(3,137) = 3.87, *p* = .011; Table S9). Higher p-tau_217_ was associated with poorer visuospatial memory (*β* = −0.20, *p* = .036; Fig. 5D,E) but not with MD, cognitive mapping or associative retrieval (all *p* ≥ .143). The visuospatial memory slope differed from the MD slope (*Δβ* = −0.28, *p* < .001) but not from the cognitive mapping slope (*Δβ* = −0.10, *p* = .230; Table S9).

Thus, among the components tested, p-tau_217_ was most closely related to visuospatial memory. Together with its association with ERC volume above, this links p-tau_217_, ERC structure and visuospatial memory, a relationship that we further tested directly in a mediation analysis (see below and Fig. 5F).

### 2.4 MTL structure–cognition associations are only partly explained by p-tau_217_

Having established both structure–cognition (tail–MD, ERC–visuospatial memory, ERC–cognitive mapping) and pathology–cognition (p-tau_217_–visuospatial memory) associations, we then tested whether right ERC volume statistically mediated the p-tau_217_–visuospatial memory association (Fig. 5F; Table S10) and whether the structure–cognition associations held after accounting for p-tau217 (Table S11).

#### 2.4.1 Right ERC volume mediates the p-tau₂₁₇–visuospatial memory association

In participants with complete 7T imaging and biomarker data (*n* = 55), right ERC volume statistically mediated the p-tau_217_–visuospatial memory relationship: the indirect effect was negative (−0.094, 95% BCa CI [-0.326, −0.013]; Fig. 5F, Table S10), indicating that higher p-tau_217_ relates to lower ERC volume and, in turn, poorer visuospatial memory. Direct and total effects were not significant in this reduced subsample (Table S10), limiting inference about residual direct effects, although a significant total effect is not a prerequisite for indirect-effect inference ^77^. In conclusion, the association between p-tau_217_ burden and poorer visuospatial memory is partially explained by right ERC volume.

#### 2.4.2 The tail-MD association is independent of p-tau_217_

We next added plasma p-tau_217_ as a covariate to each volume–cognition model, quantifying the change in standardized robust coefficients and comparing models with and without the covariate using Bayes factors (BF01 > 1 favors the model without p-tau_217_; Table S11). All associations that were significant without p-tau_217_ remained significant with it as a covariate. The ERC–visuospatial memory association was modestly attenuated (bilateral: 10%), most strongly for right ERC (13%), whose volume was associated with p-tau_217_. The ERC–cognitive mapping association was minimally attenuated (bilateral: 3%; left ERC: 0.9%), consistent with the lack of a significant association between p-tau_217_ and left ERC volume. Bayes factors were inconclusive for visuospatial memory (BF01 = 0.93–1.46) and gave anecdotal support for the model without p-tau_217_ for cognitive mapping (BF01 = 2.05–2.29). In contrast, the tail–MD association was largely unchanged (attenuation ≤ 0.3%), with anecdotal-to-moderate evidence favoring the model without p-tau_217_ (BF01 = 2.24–3.35). Thus, p-tau_217_ modestly attenuated the ERC–visuospatial memory association but left the tail–MD association unchanged (summarized in Fig. 6).

**Figure 6.**
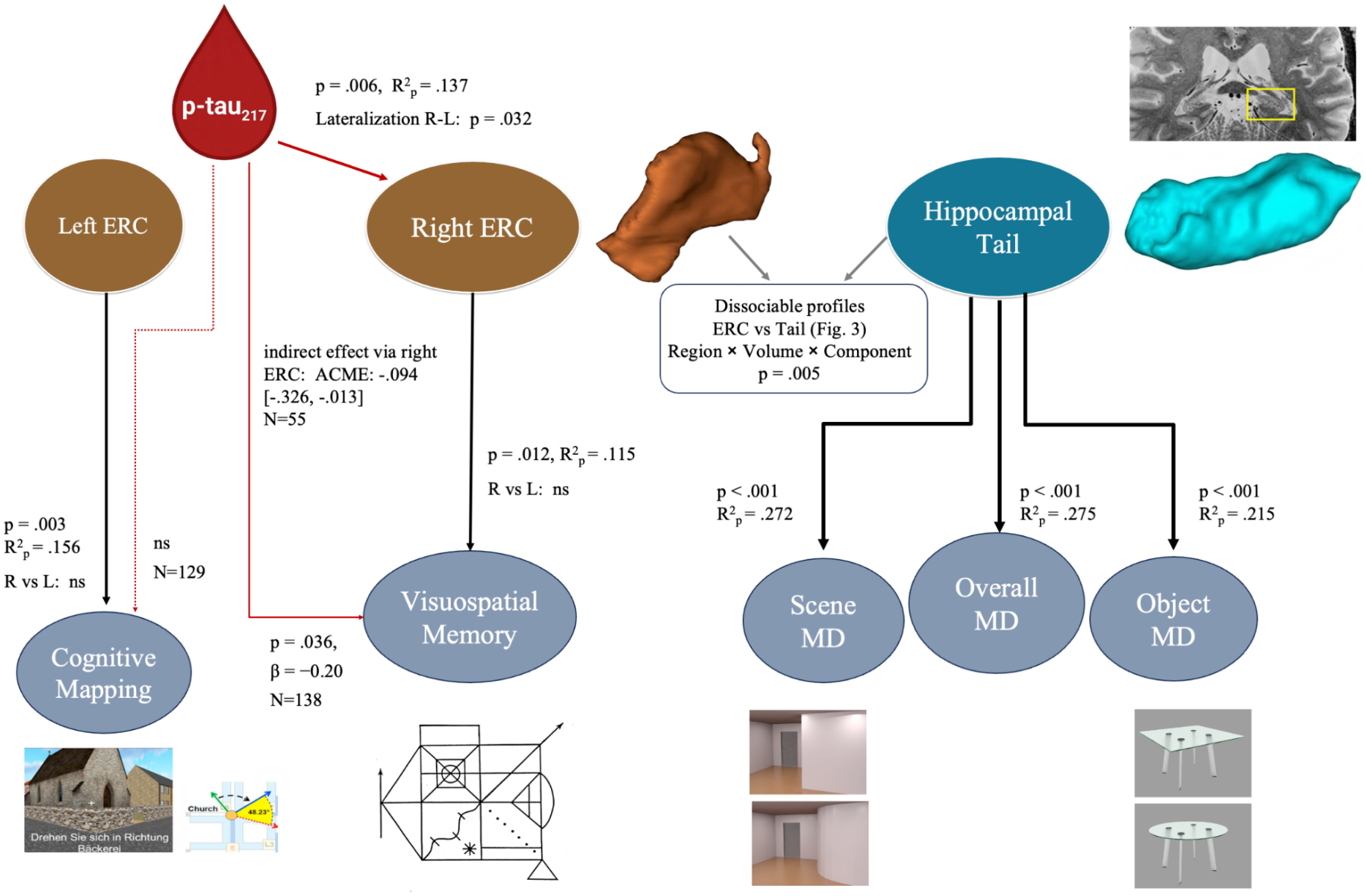
Summary of p-tau_217_-related and p-tau_217_-independent associations between medial temporal lobe volumes and cognition in older adults. Red and black arrows represent regression estimates (model direction, not causality; solid, *p* < .05; dotted, not significant; thicker arrows indicate larger effect sizes, not to scale). Red arrows show plasma p-tau_217_ associations (higher p-tau_217_ lower volume/performance; Fig. 5A,D,E; Table S9); black arrows show volume–cognition associations (larger volume, better performance; Fig. 2A; Figs. S3, S4C,F; left ERC–visuospatial memory also significant, Fig. S4D); gray arrows link the regions compared in the dissociation interaction (bilateral ERC vs. tail; Fig. 3E,F). Values are uncorrected, two-sided *p*-values with partial *R*² (*R*²ₚ) or standardized *β* for the p-tau_217_–visuospatial memory (from the p-tau_217_ x cognition interaction model); FDR-corrected values and covariates appear in the source figures, Table 2 and Supplementary Tables. “Lateralization R–L”, p-tau_217_ association with the ERC lateralization index (Fig. 5C); “R vs L: ns”, no significant hemispheric difference (Table S2); indirect effect, statistical mediation of the p-tau_217_–visuospatial memory association by right ERC volume (bootstrap 95% CI; Fig. 5F). Tail–MD, right ERC–visuospatial memory and left ERC–cognitive mapping associations also improved out-of-sample prediction (leave-one-out cross-validation; Table S7). *N* = 129–138 (p-tau_217_–cognition) and 55–59 (7T MRI subsample). ACME, average causal mediation effect; CI, confidence interval; ERC, entorhinal cortex; FDR, false discovery rate; MD, mnemonic discrimination; ns, not significant.

### 2.5. Higher education is linked to stronger tail and ERC volume–memory associations

Finally, we asked whether education, a proxy of cognitive reserve, moderates the structure–cognition associations and the p-tau_217_–ERC association (Fig. 7). If education buffers cognition against structural vulnerability, structure–cognition relationships should be weaker at higher education. For the tail–MD, ERC–visuospatial memory and ERC–cognitive mapping relationships, and for the p-tau_217_–ERC association, we fitted robust (MM-estimator) regressions including the predictor, education and their interaction, adjusting for age, sex and TIV. FDR correction was applied separately within the structure–cognition and p-tau_217_–ERC families (Table S12).

**Figure 7.**
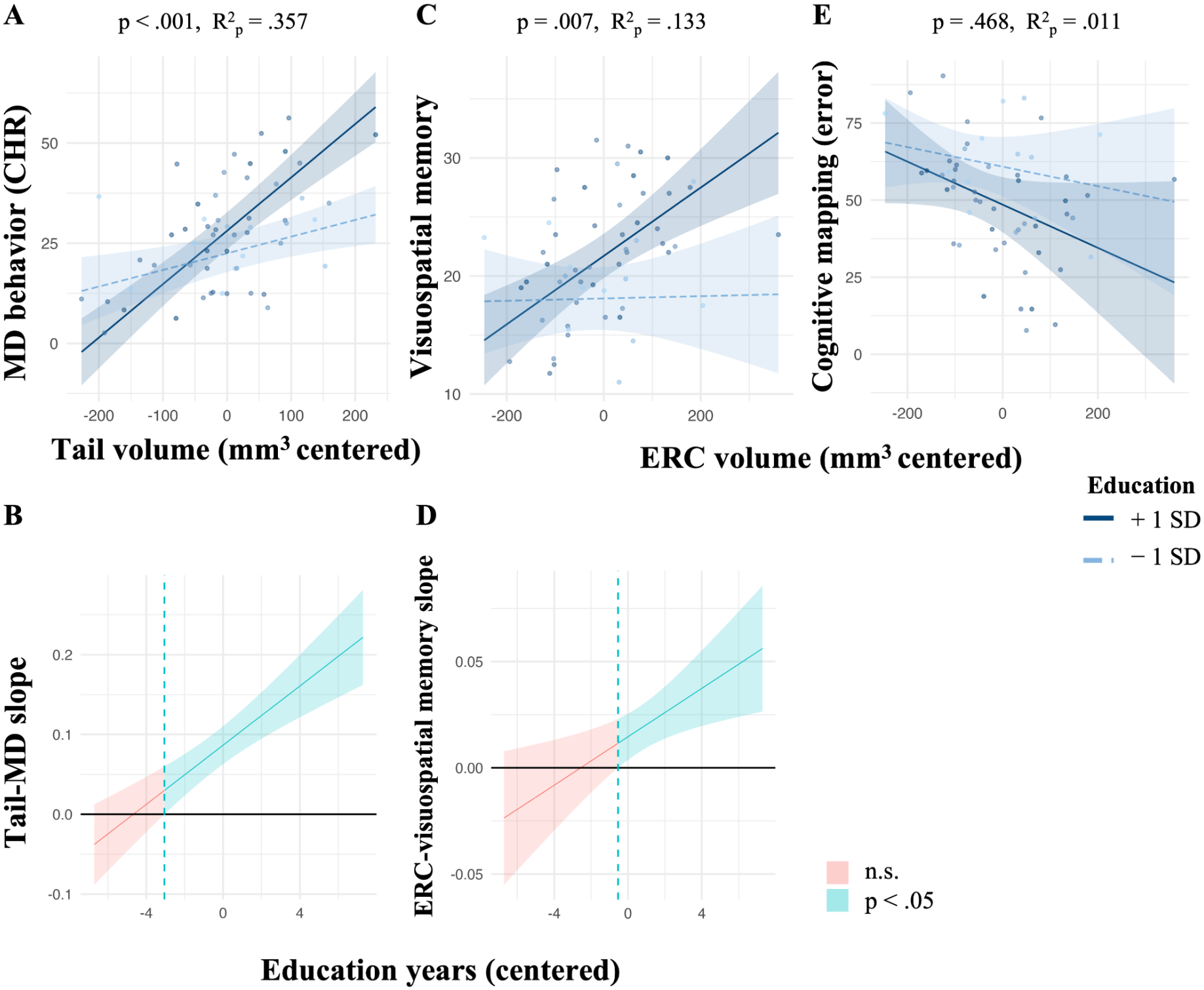
Education moderates the associations of tail and ERC volume with memory performance. All models included volume, education and their interaction, adjusted for age, sex and total intracranial volume. **A,C,E,** Model-implied (robust linear regression, MM-estimator) associations between volume and performance at low and high education (−1 and +1 *SD*; mean 15.7 years, *SD* = 2.5 years) in older adults: tail volume and mnemonic discrimination (MD; corrected hit rate, CHR) (**A**), bilateral ERC volume and visuospatial memory (**C**), and bilateral ERC volume and cognitive mapping, measured as angle error (higher values indicate worse performance) (**E**). Volumes are mean-centered. The *P* value and partial *R*² (*R*²p) of the volume × education interaction are shown above each panel. **B,D,** Johnson–Neyman plots showing how the slope (steepness) of the volume–behavior lines in **A** and **C**, respectively, changes continuously across all observed levels of education (mean-centered). Turquoise marks education levels at which the slope differs significantly from zero (*p* < .05), pink marks non-significant levels, dashed vertical lines mark the Johnson–Neyman transition points, and the horizontal black line marks a slope of zero. Lines are model estimates and shaded bands are 95% confidence intervals. Points in **A**, **C** and **E** are individual participants, shaded by education. *n* = 57 in **A**,**B,E**; 58 in **C**,**D**. ERC = entorhinal cortex.

Education moderated the tail–MD association (volume × education: *t* = 5.26, *p* < .001, *p*_FDR_ < .001, partial *R*² = 0.357; Fig. 7A; Table S12), with the conditional slope significant above ∼12.4 years of education (mean = 15.7, *SD* = 2.5 years; Fig. 7B). This moderation remained significant after excluding the two most extreme education values (*t* = 2.99, *p* = .004). The interaction accounted for an additional 9% of variance (Δ*R*² = 0.09). Education likewise moderated the bilateral ERC–visuospatial memory association (*t* = 2.80, *p* = .007, p_FDR_ = .011, partial *R*² = 0.133; Fig. 7C), with the conditional slope significant above ∼15.2 years (Fig. 7D). There was no evidence for moderation of the ERC–cognitive mapping association (*p* = .468, partial *R*² = 0.011; Fig. 7E) or of the p-tau_217_–ERC association, for either right or bilateral ERC (all *p* > .64; Table S12). Thus, higher education was associated with stronger coupling of tail and ERC volume with memory performance, but not with how p-tau_217_ relates to ERC volume.

## 3. Discussion

Studies of aging trajectories and of the transition from aging to early Alzheimer’s disease have identified episodic memory and spatial navigation as important markers of vulnerability ^15,22,78–81^. Many studies treat episodic memory and spatial navigation as measurement-agnostic constructs ^82^, or as a single marker of medial temporal lobe (MTL) integrity, implying that findings generalize across studies irrespective of the specific measure used. Our results challenge this assumption. Although the subcomponents we measured all support episodic memory, and episodic memory and spatial navigation are inter-related, these components mapped onto different MTL subregion volumes. MD mapped preferentially onto the hippocampal tail, visuospatial memory and cognitive mapping onto the ERC, and associative memory retrieval onto none; a region × component interaction showed these profiles to be dissociable. Crucially, these relationships differed with respect to age, p-tau_217_ and education (a proxy of reserve). None was significant in young adults, while the tail–MD association was significantly stronger in older adults. Right ERC volume statistically mediated the association between higher p-tau_217_ and poorer visuospatial memory, whereas the tail–MD association was independent of p-tau_217_. Higher education was associated with stronger, rather than weaker, structure–memory associations. Our anatomically highly resolved approach shows that findings obtained with one measure of episodic memory or navigation cannot be assumed to generalize to others. This has implications for how we can study the transition between aging and early preclinical disease trajectories as well as early disease progression in AD.

The strongest association in our study linked the hippocampal tail to MD. It generalized across object and scene stimuli, was regionally specific, and held in out-of-sample cross-validation. This extends accounts of long-axis specialization, in which the posterior hippocampus supports detailed and the anterior hippocampus more generalized representations ^8,9,43,83^, to structural individual differences. Notably, the effect localized to a long-axis segment rather than a cytoarchitectonic subfield: although work on MD has focused on DG/CA3 ^16,17,25,49^, no hippocampal subfield in head or body contributed independently while the tail did. A higher DG proportion in the tail could account for this, but the evidence is inconsistent ^9,84^. Alternatively, the tail differs from head and body in gene expression ^8,85^, DG granule neuron populations ^85^, and connectivity, with preferential anatomical connections to medial parietal and occipital cortex ^43^ and functional coupling with the parietal memory network ^86^. Combining subfield volumetry with cellular or microstructural markers could identify which of these properties underlies high-fidelity memory.

The tail–MD association was specific to older adults and independent of p-tau_217_. Tail volume did not differ between age groups, whereas head–body volume was markedly lower in older adults, consistent with greater age-related loss in the head than the tail ^14,87–89^, although posterior atrophy has also been reported ^90^. The region that best explained cognitive variability was therefore not the one showing the clearest age difference. This fits longitudinal evidence that ERC and perirhinal cortex atrophy earlier than the posterior MTL in preclinical AD ^14^. However, tau-PET evidence in cognitively unimpaired older adults indicates that anterior MTL tau can still relate to distant posterior hippocampal atrophy independently of cortical amyloid-β ^91^. Tail variability may therefore reflect other non-amyloid processes, such as primary age-related tauopathy ^92^, which could be tested directly with tau-PET in amyloid-negative individuals.

The ERC showed a distinct profile regarding its relationship to cognition, unrelated to MD: left ERC volume was related most strongly to cognitive mapping and bilateral ERC volume to visuospatial memory, consistent with the role of the ERC in spatial representation ^22,27,35^ and grid-cell-like computations ^23^. Specifically, entorhinal computations can support cognitive mapping across both learning and retrieval — continuously updating self-location from environmental and self-motion cues to provide a spatial coordinate frame to which landmark identities can be bound, and at test computing goal-directed vectors from the current location toward target landmarks ^23,93^. Tail volume, conversely, was unrelated to cognitive mapping, despite cognitive-map accounts of the hippocampus ^3,23^ and reports linking posterior ^9,94^ and whole-hippocampal volume ^95,96^ to navigation. In cognitively unimpaired older adults, spatial navigation may rely mostly on distributed network properties rather than the volume of single hippocampal segments ^1^, to an extent that contrasts the MD. Contrary to our expectation, associative retrieval was not associated with CA3 or any other MTL subregion; it may likewise depend mostly on distributed hippocampal–cortical interactions.

Unlike the tail, ERC volume was linked to a biomarker of pathology: right ERC volume statistically mediated the p-tau_217_–visuospatial memory association. This extends previous findings that MTL atrophy mediates the relationship between CSF p-tau_181_ and visuospatial recall across the AD continuum ^97^ to cognitively unimpaired older adults and a plasma-based marker of AD pathology. Visuospatial memory has also been reported to be linked to amyloid deposition more sensitively than verbal memory in subjective cognitive decline ^98^. Likewise, whereas prior T1-weighted MRI work in cognitively unimpaired older adults found no association between MTL gray matter and delayed verbal word-list recall ^91^, combining 7T subregion volumetry with targeted cognitive paradigms here revealed subregion-specific volume–memory links. Together with the early vulnerability of the ERC to AD pathology ^10,35,52,53,99,100^, these findings point to visuospatial memory as a promising behavioral marker of early AD pathology: it was the only component associated with p-tau_217_, and this association was significantly stronger than the p-tau_217_-MD but not the p-tau_217_-cognitive mapping link.

The p-tau_217_-ERC association was stronger in the right hemisphere. Asymmetry has been documented in ERC structure ^61–63^ and in preclinical AD pathology ^64–67^ and could reflect anatomical differences, functional specialization, differential vulnerability to pathology ^64,101^ or inclusion bias if certain memory tests are used to exclude individuals as cognitively impaired. For instance, steeper right-hemisphere temporo-parietal Aβ accumulation with higher p-tau_217_ has been reported in Aβ-positive cognitively unimpaired older adults ^101^. As cognitive mapping related primarily to left ERC volume, this right-weighting may explain why p-tau_217_ was associated with visuospatial memory but not cognitive mapping performance. Because formal tests of hemispheric differences in the ERC-cognition associations were not significant, this pattern requires replication.

Establishing subregion-specific structure–cognition relationships is important for research and for future clinical practice, because the pathologies that drive the transition from aging to AD do not affect the MTL uniformly. Neurofibrillary tau pathology begins in the transentorhinal region and the superficial layers of the ERC ^100^ and advances along their projections into the hippocampus in a subfield-specific sequence, involving CA1 and subiculum before CA2/3 and the dentate gyrus ^100,102^; tangles spreading from the anterolateral ERC may reach the posterior hippocampus ^32,103^ before this is reflected in plasma p-tau_217_ or in measurable atrophy. Our finding that p-tau_217_ related to ERC but not tail volume, and to visuospatial memory, is consistent with this early entorhinal stage. AD is also frequently accompanied by hippocampal co-pathology, notably TDP-43, which is likewise subfield-specific ^15^, can add to hippocampal atrophy and memory impairment, and has no established in vivo biomarker. Subfield-resolved volumetry combined with subfield-specific cognitive measures is currently one of the few approaches to identify and separate such contributions in vivo. For research, these mappings yield testable predictions about which cognitive function declines when pathology reaches a given subregion. Clinically, they could inform staging, the detection of co-pathology that may modify the response to disease-modifying treatment, and the choice of cognitive outcome measures matched to the anatomical stage of disease.

Education moderated the associations for both memory components (tail–MD and ERC–visuospatial memory), but not the ERC–cognitive mapping or p-tau_217_–right ERC associations. As a proxy of cognitive reserve, education would be expected to reduce the dependence of cognition on regional volume and provide a performance advantage at smaller volumes ^46–48^; instead, higher education was associated with stronger coupling and superior memory performance primarily at larger tail and ERC volumes. Evidence on a buffering role of education is mixed: longitudinal associations of education with cognitive and brain decline do not support these reserve predictions ^70,104^, although education has been linked to slower decline, lower tau and greater gray matter volume in AD ^105^. Consistent with our findings, a cross-sectional study in unimpaired older adults also reported stronger hippocampal volume–memory associations at higher education ^69^. One possibility is that education — and the lifelong cognitive resources it indexes — may act as functional “software” (for example, via more effective encoding strategies or frontoparietal control) that capitalizes on intact MTL structural capacity. As our data are cross-sectional, this interpretation remains tentative and cannot exclude lifelong co-variation between education and brain maintenance; longitudinal studies should test whether tail integrity, together with education, predicts better-maintained MD, including in individuals accumulating pathology.

Several limitations apply. First, our older sample was high-performing and highly educated, and may thus differ from the broader older population in socioeconomic status, health, reserve and brain maintenance, which limits generalizability ^46–48^. Second, the cross-sectional design precludes conclusions about change, and the mediation is statistical rather than causal. Third, the ecological validity of the cognitive mapping task is partially limited due to the lack of body movements and the limited immersion into the virtual environment. Fourth, education is an imperfect proxy of cognitive reserve. Interventions targeting the tail and ERC, for example using brain stimulation, will be needed to establish causal structure–cognition relationships.

In sum, we show that structure–cognition relationships in aging need to be investigated at the level of specific MTL subregions, with specific measures of episodic memory and spatial navigation. Taking p-tau_217_ into account, we identify contrasting profiles: a hippocampal tail–MD relationship that is largely independent of AD-related pathology, and an entorhinal–visuospatial memory relationship partially explained by p-tau_217_. Without a pathology marker, both would appear as individual variability in old age. Longitudinal studies combining high-resolution imaging with pathology markers are needed to determine the extent to which these components reflect distinct processes related to aging, AD pathology and reserve.

## 4. Methods

### 4.1 Participants and study design

This cross-sectional study analyzed baseline data from a wider web-based cognitive training intervention. Community-dwelling older adults (OA; aged ≥ 60 years) living in or around Magdeburg, Germany, were recruited through newspaper advertisements and the local Z03 cohort (“Z03—Human molecular imaging aging and SuperAging cohort,” part of the Collaborative Research Centre [CRC] 1436 “Neural Resources of Cognition,” www.sfb1436.de) ^106^. Eligibility required normal cognitive function (MMSE ≥ 24) and home internet access; exclusion criteria were neurological or psychiatric disorders, major medical conditions (including diabetes), psychoactive medication use and substance use disorders (full Z03 inclusion and exclusion criteria are detailed elsewhere ^106^). Young adults (YA) were university students recruited via online advertisements. The study protocol was approved by the Ethics Committee of the Medical Faculty of Otto-von-Guericke University Magdeburg (191/19), and all participants gave written informed consent in accordance with the Declaration of Helsinki.

All 162 OA completed the behavioral session, and 139 additionally provided a fasting blood sample for plasma biomarker quantification (p-tau_217_, Aβ_42/40_); because not all participants completed every measurement, sample sizes vary across analyses. Depending on available resources and scanning eligibility, 69 of the 162 OA underwent a subsequent 7T MRI session; 9 were excluded for poor T2-weighted image quality and 1 for an incidental finding, leaving 59 OA in the final MRI sample (56 of whom also had p-tau_217_ data). An additional 56 YA completed the same cognitive tasks and 7T MRI protocol, with 4 excluded due to poor T2-weighted image quality, leaving 52 YA in the final MRI sample. Behavioral testing and blood sampling took place at the German Center for Neurodegenerative Diseases (DZNE) Magdeburg, and MRI at the 7T facility of the Department of Biomedical Magnetic Resonance, Otto-von-Guericke University Magdeburg. Participants received compensation for their time. Table 1 summarizes the characteristics of each subsample.

### 4.2 7T MRI data acquisition

MRI data were acquired on a MAGNETOM 7T Plus scanner (Siemens Healthineers) with an 8-channel transmit and 32-channel receive head coil (Nova Medical), using the TrueForm B1 shim mode for both sequences. A whole-brain T1-weighted image was acquired with a 3D MP2RAGE (magnetization-prepared 2 rapid acquisition gradient echoes) sequence: 0.6 mm isotropic voxels, 320 sagittal slices, field of view (FoV) 220 × 220 mm², matrix 368 × 368, repetition time (TR) 4,800 ms, echo time (TE) 2.09 ms, inversion times (TI1/TI2) 900/2,750 ms, flip angles 5°/3°, echo spacing 6.3 ms, turbo factor 280, bandwidth 250 Hz per pixel, GRAPPA factor 2 (32 reference lines), partial Fourier 7/8 in the phase- and slice-encoding directions, acquisition time (TA) 14 min 26 s. A high-resolution T2-weighted 2D turbo spin-echo (TSE) image was acquired perpendicular to the long axis of the hippocampus: 0.4 × 0.4 × 1.0 mm³ voxels (no interpolation), 55 coronal-oblique slices, 10% slice gap, FoV 224 × 224 mm², matrix 512 × 512, TR 8,020 ms, TE 79 ms, refocusing flip angle 60° with hyperechoes, turbo factor 9, echo spacing 13.2 ms, bandwidth 155 Hz per pixel, no parallel imaging, TA 7 min 47 s.

### 4.3 Structural MRI processing

#### 4.3.1 Total intracranial volume

The T1-weighted MP2RAGE images were processed with the Computational Anatomy Toolbox (CAT12, v. 12.9 ^107^ in SPM12 r7771; Wellcome Centre for Human Neuroimaging, London, UK) running on MATLAB R2024b (MathWorks, Natick, MA). Background noise in the MP2RAGE uniform (UNI) images was removed before processing. Images were bias-field corrected, spatially normalized and segmented into gray matter, white matter and cerebrospinal fluid. Total intracranial volume (TIV) was estimated from the native-space tissue segments and included as a covariate in all volumetric analyses to account for differences in head size.

#### 4.3.2 Medial temporal lobe subregion segmentation

Hippocampal subfield and entorhinal cortex (ERC) volumes were obtained in native T2-weighted space with Automatic Segmentation of Hippocampal Subfields (ASHS) ^6^ and the Magdeburg 7T atlas ^5^, using the T2-weighted (0.4 × 0.4 × 1.0 mm³) and MP2RAGE images as inputs. The atlas labeled cornu ammonis 1 (CA1), CA2, CA3, dentate gyrus (DG) and subiculum (Sub) across the hippocampal head and body, the hippocampal tail as a single undivided region, and the ERC. CA2 was not analyzed due to its small size, nor were other cortical labels (perirhinal and parahippocampal cortex), which were outside our regions of interest. To obtain hippocampal head and body volumes, the subfield labels were combined and divided at the uncus ^5^: slices on which the uncus was visible were assigned to the head, and the body began on the first slice posterior to it. Bilateral volumes were computed as the mean of the left and right hemispheres for each region of interest; hemisphere-specific volumes were used in the laterality analyses.

#### 4.3.3 Medial temporal lobe segmentations quality control

All ASHS segmentations were inspected slice by slice in each hemisphere, with participants randomly split between two raters, and major labeling errors were corrected manually following the Hippocampal Subfields Group recommendations ^108^. To assess inter-rater reliability, both raters independently corrected the segmentations of 15 participants (10 OA, 5 YA). For each region of interest and hemisphere, we computed the intraclass correlation coefficient ^109^ (ICC, measures the volume consistency between raters) and the Dice coefficient (considers also the spatial overlap of the corrected segmentations); agreement was high (all ICCs ≥ 0.80; all Dice coefficients ≥ 0.94). T2-weighted images were excluded if they showed excessive motion artifacts (ghosting, banding or ringing), did not cover the full extent of the medial temporal lobe or when the stratum radiatum lacunosum and moleculare (SRLM) landmark was not visible (9 OA, 4 YA).

### 4.4 Behavioral paradigms measuring cognitive functions

Tasks were administered in a single session in a fixed order: an MD task of objects and scenes, a visuospatial memory task, an associative memory retrieval task, and a cognitive mapping spatial navigation task.

#### 4.4.1 Mnemonic discrimination task

Mnemonic discrimination (MD) was assessed with the mnemonic discrimination task for objects and scenes (MD-OS) ^18,19,71^ (Fig. 1A). The task measures participants’ ability to discriminate between previously encountered stimuli and perceptually similar lures. Images were presented in sequences of four, each containing only objects or only scenes on a gray background. The first two images of a sequence were new; the third and fourth were either exact repetitions (repeats) or similar but non-identical versions (lures) of the first and second, respectively (two-back format). Object lures differed in local features and scene lures in global features such as spatial geometry, while color, position, size and viewpoint were held constant. Participants classified every image as “old” or “new” by button press; the transition from encoding to test within a sequence was not signaled. Each image was shown for 3 s, with a 1.9-s interstimulus interval and a 2.6-s inter-sequence interval. Two runs separated by a short break yielded 24 trials per test condition (object repeats, object lures, scene repeats and scene lures; 12 per run), and sequence order was counterbalanced across stimulus category and trial type. Stimuli were selected on the basis of item-level accuracy from an independent validation study ^71^. Performance was quantified as the corrected hit rate (CHR): the percentage of “old” responses to repeats (hits) minus the percentage of “old” responses to lures (false alarms), computed separately for objects and scenes and for overall MD (pooled trials of both categories).

#### 4.4.2 Cognitive mapping task

We administered a virtual cognitive mapping task probing the formation and retrieval of an allocentric cognitive map, an internal representation of the spatial relationships between landmarks in a learned environment ^21^ (Fig. 1B). The virtual town contained nine landmark buildings typical of a German town (for example, a bakery, a church and a supermarket) and was shown on a laptop; participants responded via the keyboard. During learning, participants were driven as passengers along an indirect 480-m route. Each learning cycle comprised two passive traversals followed by a probe trial in which movement paused at every junction and participants indicated the direction in which to continue; cycles were repeated until the route was reproduced without error. After a delay of approximately 20 minutes and a free recall test of the landmarks, participants completed 16 cognitive map trials. In each trial, participants were virtually positioned facing one of the nine landmarks and instructed to rotate to face the direction of a specified target landmark. The target landmark was not visible from any orientation during the test, ensuring that participants relied on their internal cognitive map representation rather than visual cues. Cognitive mapping performance was quantified as the angle error, the absolute difference between the indicated and correct directions (0–180°), averaged across trials; lower values indicate a more accurate cognitive map performance.

#### 4.4.3 Associative memory retrieval task

Associative memory retrieval was assessed with a computerized version of the Object-in-Scene Recall (OiS) task run on a laptop (Fig. 1C); a digital version of the task is described in ref. ^110^. At encoding, participants memorized 75 room–object–location associations. An immediate retrieval test followed to verify encoding. At retrieval, approximately 30 min later, each room was shown with one location cued, and participants chose the object previously shown at that location from three options by key press: the target, an internal lure (an object from the same room but a different location) and an external lure (an object not shown in that room). Performance was quantified as the percentage of retrieval trials on which the target was chosen (% correct; chance = 33.3% with three alternatives).

#### 4.4.4 Visuospatial memory task

Visuospatial memory was assessed with the Taylor Complex Figure Test ^20^, a neuropsychological measure of visuospatial construction and visual memory (Fig. 1D). Participants first copied the figure without a time limit (copy). The figure and their copy were then removed, and participants reproduced the figure from memory 3 min later (immediate recall) and again after 30 min (delayed recall). Participants were not told in advance about the immediate and delayed recall, so that it measured incidental retention. Each of the figure’s 18 elements was scored for accuracy and placement following the standard criteria (2 points if correct and properly placed; 1 if correct but misplaced, or distorted but properly placed; 0.5 if distorted and misplaced; 0 if absent or unrecognizable), giving a maximum of 36 points per drawing. The visuospatial memory score was the mean of the immediate and delayed recall scores.

### 4.5 Blood sampling and plasma p-tau_217_ quantification

Fasting venous blood was drawn predominantly in the morning (typically between 8:00 and 10:00) by trained study assistants, using standard EDTA, serum, and lithium-heparin tubes. EDTA samples for Alzheimer’s disease (AD) biomarker quantification were centrifuged at 2,000 × g at room temperature for 10 min, after which plasma was aliquoted and stored at −80 °C until analysis. Concentrations of plasma p-tau_217_, Aβ_1-40_ and Aβ_1-42_ were quantified at the Department of Psychiatry and Psychotherapy, University Medical Center Göttingen. Aliquots of 500 µL EDTA plasma were thawed at room temperature, vortexed, and centrifuged at 10,000 × g for 10 min before measurement on the fully automated Lumipulse G600II platform (Fujirebio) using the plasma p-tau_217,_ Aβ_1-40_ and Aβ_1-42_ immunoreaction cartridges, following the manufacturer’s protocol. Quality control material was analyzed before and after each run and met manufacturer specifications; assay precision was < 5% CV across runs. All samples were measured as single determinations. The AT composite term was computed as (1/Aβ_42/40_ ratio) × p-tau_217_, an alternative measure proposed to be sensitive to AD-related cognitive decline ^106^. For additional details on the blood sampling protocol, see ^106^.

### 4.6 Statistical Analyses

All statistical analyses were performed in R (version 4.5.2) ^111^. Unless stated otherwise, models were fitted with robust linear regression (MM-estimator; “lmrob” function, robustbase package v. 0.99-7 ^112^) to limit the influence of outliers and high-leverage observations, with a fixed random seed set to ensure reproducibility of its random subsampling initialization. Ordinary least squares (OLS) regression was used where a method is defined for or implemented with OLS (dominance analysis, cross-validation, mediation, and Bayes factors) or where repeated observations per participant required participant-clustered standard errors (package fixest v0.14.2 ^113^), with follow-up contrasts estimated via emmeans (v2.0.4 ^114^). Partial R² (R²p) was computed from the predictor’s *t* statistic as *t*²/(*t*² + df), where df is the residual degrees of freedom. All tests were two-sided (α = .05). To characterize baseline relationships among the cognitive measures in older adults, we computed unadjusted, pairwise complete-case Pearson correlations across the six measures (overall, object, and scene MD; visuospatial memory; cognitive mapping; and associative retrieval; *n* = 143–154), with false discovery rate correction applied across all 15 unique pairs (Fig. S1, Table S1).

A uniform covariate scheme was applied across analyses. In older adults, models with a cognitive outcome were adjusted for age, sex, and years of education, and additionally for TIV whenever a regional brain volume was included; models with a volumetric outcome were adjusted for age, sex, and TIV. In mediation analyses, both mediator and outcome models included the common set of age, sex, TIV, and years of education. Analyses involving young adults (within-group models and age-group comparisons) omitted education because young adults were university students still in education, giving a restricted range that reflected age rather than completed attainment. Across all biomarker analyses, plasma p-tau_217_ (and the AT composite) was natural-log-transformed to reduce right skew. In cross-component interaction models, cognitive scores were z-scored within component, with cognitive mapping (angle error) sign-reversed beforehand so that higher values denote better performance across all components.

### Brain structure-cognition analyses

#### 4.6.1 Primary brain volume–cognition models and hemispheric specificity

To relate medial temporal lobe (MTL) subregion volumes to cognition in older adults, we fitted a separate robust linear regression model for each of the six bilateral regions of interest (ROIs)—entorhinal cortex (ERC), subiculum, CA1, CA3, dentate gyrus (DG), and hippocampal tail—predicting each of the four cognitive outcomes: overall mnemonic discrimination (MD; pooled across object and scene trials), visuospatial memory recall, cognitive mapping, and associative retrieval (Table 2). Benjamini–Hochberg false discovery rate (FDR) correction was applied across the six ROI models within each cognitive component. For the hippocampal tail, MD was additionally analyzed separately for object and scene stimuli (Fig. S3).

ROIs with at least one association surviving FDR correction (hippocampal tail and ERC) were carried forward for all of their associations significant at the uncorrected level (*p* < .05: tail–MD, ERC–visuospatial memory, and ERC–cognitive mapping) to test hemispheric specificity. Left and right volumes were modeled first separately (Fig. S4) and then jointly in a single model so that each coefficient reflected one hemisphere adjusted for the contralateral hemisphere and covariates (Table S2). In joint models, volumes and outcomes were z-scored to yield fully standardized coefficients (*β*). Hemispheric differences (*Δβ* = *β_right_* − *β_left_*) were tested with a linear hypothesis test of *β_left_* = *β_right_* (car v. 3.1.5 ^115^; *F*(1, *df*) using the robust covariance matrix). Conclusions were unchanged when tested on unstandardized volumes.

#### 4.6.2 Relative importance of MTL regions (dominance analysis)

To describe how explained variance is distributed among correlated MTL subregions when all compete simultaneously, we conducted a post hoc dominance analysis using the Lindeman–Merenda–Gold (LMG) method ^116^ (relaimpo package v2.2-7) ^117^ in OLS regression. For each cognitive outcome (n = 55-58), all six bilateral ROI volumes were entered into one model with the standard covariates entered first, so that LMG weights apportion only the variance explained by the regions beyond covariates. We computed 95% bootstrap percentile confidence intervals (5,000 case resamples). This analysis was descriptive and not used for formal inference (Table S3).

#### 4.6.3 Region × volume × component and long-axis interaction models

To test directly whether the hippocampal tail and ERC showed dissociable cognitive profiles in older adults, we fitted a post hoc region × volume × component OLS model across bilateral tail and ERC and across MD, visuospatial memory, and cognitive mapping (*n* = 58 unique participants: 57–58 per component), with standard covariates and participant-clustered standard errors (package fixest) as linear mixed-effects models did not converge reliably. Regional volumes were z-scored within region so that slopes were standardized. The three-way interaction was evaluated with a cluster-robust Wald *F*-test, and follow-up estimates— interaction contrasts, within-region component contrasts, within-component region differences, and simple slopes—were extracted from the same covariance matrix. Benjamini–Hochberg FDR correction was applied to the three interaction contrasts and, separately within each region, to the three component contrasts; region differences within components and simple slopes are reported unadjusted (Tables S4, S5).

To test long-axis specificity for MD, we fitted an analogous region × volume model across hippocampal head, body, and tail (*n* = 57; Fig. 4A), using the same covariates, clustered estimation, omnibus Wald *F*-test, and FDR-corrected pairwise slope contrasts (Table S6). Model-implied regression lines and 95% confidence intervals in figures were evaluated at mean values of continuous covariates (details in figure legends).

#### 4.6.4 Out-of-sample prediction (leave-one-out cross-validation)

To evaluate whether the observed structure–cognition associations generalize to unseen individuals, we performed leave-one-out cross-validation (LOOCV) in older adults using OLS models predicting MD, visuospatial memory, and cognitive mapping from a single regional volume plus standard covariates, within the same complete-case sample per component (*n* = 57–58). Bilateral tail and ERC volumes were evaluated in all three components; whole-hippocampal and head–body volumes were additionally evaluated for MD (long-axis specificity), and left and right ERC volumes for visuospatial memory and cognitive mapping. For each participant *i*, the held-out prediction was computed analytically as ŷ₍₋ᵢ₎ = yᵢ − eᵢ / (1 − hᵢᵢ), where eᵢ and hᵢᵢ are the residual and leverage from the full-sample fit (equivalent to refitting *n* times). Predictive accuracy was quantified as R²pred = 1 − PRESS / SS_total_, where PRESS is the sum of squared LOOCV prediction errors and negative values indicate prediction worse than the sample mean. Each region’s out-of-sample gain was defined as ΔR²_pred_ = R²_pred_ (full model) − R²_pred_ (covariates-only model). OLS matches the squared-error loss minimized by R²_pred_ and permits exact analytic computation. LOOCV metrics are reported descriptively (Table S7); inference rests on the robust regression models.

#### 4.6.5 Aging-specificity and age-group volume comparisons

To test whether the structure–cognition associations observed in older adults are specific to old age, we analyzed an independent sample of young adults (*n* = 52; *n* = 50–52 with complete cognitive data per task) tested, scanned, and segmented with identical protocols. First, the three primary associations (tail–MD, ERC–visuospatial memory, ERC–cognitive mapping) were re-fitted in young adults, adjusted for age, sex, and TIV (Fig. S5). Second, in the combined MRI sample (*n* = 111 total; complete-case *n* = 109 for MD and *n* = 108 for visuospatial memory and cognitive mapping), we tested age group × volume interactions for each association, adjusted for sex and TIV (omitting age owing to collinearity with age group), with volumes grand-mean-centered across the combined sample; simple slopes were estimated when interactions were significant. Third, to test anatomical specificity, the MD interaction model was re-fitted with whole-hippocampal volume in place of tail volume (*n* = 109). Finally, to distinguish differences in coupling from mean structural differences, we compared regional volumes (tail, head–body, whole hippocampus, left, right and bilateral ERC; *n* = 111) between age groups using two-sided robust linear models adjusted for sex and TIV, reporting unadjusted Cohen’s *d* on raw volumes as a descriptive effect size (Fig. 4D–F, Fig. S6).

#### 4.6.6 Moderation by education

We tested whether years of education moderated the three primary structure–cognition associations in older adults (tail–MD, *n* = 57; bilateral ERC–visuospatial memory, *n* = 58; bilateral ERC–cognitive mapping, *n* = 57) and the p-tau_217_–ERC association (right and bilateral ERC, *n* = 56). Each robust regression model included the predictor, education, and their interaction, adjusted for age, sex, and TIV, with predictors and education mean-centered (p-tau_217_ log-transformed before centering). Interaction terms were tested with *t*-tests, with Benjamini–Hochberg FDR correction applied separately within the structure–cognition (three tests) and p-tau_217_–ERC (two tests) families (Table S12). Significant interactions were probed with the interactions package (v1.2.0 ^118^) by computing model-implied associations at ±1 SD of education (continuous covariates at their means, sex at its reference level) and with the Johnson–Neyman technique ^119^ to identify the range of education (years) over which the conditional slope differed significantly from zero. Robustness of the tail–MD moderation was assessed by excluding the two participants with the most extreme education values (9 and 23 years); variance added by the interaction was quantified as the change in robust model R^2^ (ΔR²).

### Blood biomarker-related analyses

#### 4.6.7 Plasma biomarker associations with MTL regional volume

In older adults with quality-controlled 7T MRI and plasma biomarker data (*n* = 56), regional volume was regressed on log plasma p-tau_217_ using robust regression with the standard covariates. Analyses focused on the cognitive-correlate ROIs (hippocampal tail and ERC), modeling left and right ERC separately given documented hemispheric asymmetries in ERC structure and AD-related neurodegeneration ^61–66^, with Benjamini–Hochberg FDR correction across the three models (right ERC, left ERC, and tail; Table S8). In a secondary analysis, log p-tau_217_ was replaced by the log-transformed AT composite (defined above; Fig. S7, Table S8). For comparison with the hemisphere-specific models, bilateral ERC volume was also regressed on log p-tau217 and the log-transformed AT composite without multiple-comparison correction (Fig. S7A,B). To test ERC asymmetry directly, we computed a normalized lateralization index, *LI* = (*R* − *L*)/(*R* + *L*) (negative values indicate smaller right relative to left volume), and regressed it on log p-tau_217_ with the same covariates; the corresponding hippocampal-tail LI served as a specificity control. Because these lateralization models followed up the hemisphere-separated analyses, they were not corrected for multiple comparisons.

#### 4.6.8 Plasma p-tau_217_ × cognitive component interaction analysis

To test whether plasma p-tau_217_ related differently across cognitive components, we fitted a single OLS model in all older adults with plasma and behavioral data (*n* = 138; 129–138 per component) with log p-tau_217_, cognitive component (MD, visuospatial memory, cognitive mapping, and associative retrieval), their interaction, standard cognitive covariates, and participant-clustered standard errors (package “fixest”). The omnibus interaction was evaluated with a cluster-robust Wald *F*-test. component-specific slopes and three planned pairwise contrasts (visuospatial memory vs. MD, visuospatial memory vs. cognitive mapping, and cognitive mapping vs. MD) were estimated using the cluster-robust covariance matrix and standardized by multiplying by the SD of log p-tau_217_, giving the SD change in cognition per 1-SD higher log p-tau_217_. Because these estimates decompose the omnibus interaction and the contrasts were planned, they are reported unadjusted (Table S9).

#### 4.6.9 Mediation analysis: p-tau_217_ - ERC - visuospatial memory

To test whether right ERC volume statistically mediated the association between plasma p-tau_217_ and visuospatial memory, we fitted a mediation model in participants with complete plasma, 7T MRI, and visuospatial memory data (*n* = 55) using the package *mediation* ^120^ (v. 4.5.1). Two OLS models were fitted—right ERC volume on log p-tau_217_, and visuospatial memory on log p-tau_217_ and right ERC volume—under the common covariate set. Continuous variables were z-scored within the analysis sample so that estimates represent SD differences in visuospatial memory per 1-SD higher log p-tau_217_. We estimated the average causal mediation effect (ACME; indirect effect), average direct effect (ADE), and total effect (*ACME* + *ADE*), with inference based on 20,000 nonparametric bootstrap resamples and 95% bias-corrected and accelerated (BCa) confidence intervals (significant when excluding zero; Table S10). Given the cross-sectional design, these estimates reflect statistical associations rather than causal or temporal ordering.

#### 4.6.10 Attenuation of structure–cognition associations by plasma p-tau_217_

For each primary structure–cognition pairing, we fitted two robust regressions with continuous variables z-scored: cognitive performance regressed on regional volume and standard covariates, without and with log plasma p-tau_217_. We report the standardized volume coefficient (*β*) and *p*-value from both models together with percentage attenuation, (*β_unad_*_j*usted*_ − *β_ad_*_j*usted*_)/*β_unad_*_j*usted*_ × 100 (Table S11); attenuation was not interpreted where the unadjusted association was non-significant, because percentage change in a near-null coefficient is unstable. Evidence for or against adding p-tau_217_ was further quantified with Bayes factors (function “lmBF”, BayesFactor package v. 0.9.12.4.8 ^121^; default priors) computed on the corresponding OLS model pairs. *BF*_01_ denotes the marginal likelihood of the model without p-tau_217_ relative to the model with it (*BF*_01_ > 1 favors the simpler model without p-tau_217_; conventional thresholds: 1–3 anecdotal, 3–10 moderate, >10 strong) ^122^.

### 4.7 Statistics and reproducibility

Sample size was determined by participant availability and scanning resources within the cohort. Sample sizes differ across outcomes owing to incomplete cognitive, biomarker, or imaging data and are reported in Table 1 and all figure legends and tables. No data were excluded beyond participants failing predefined MRI quality-control criteria (9 OA, 4 YA) and one OA excluded for an incidental finding; remaining outliers were down-weighted via robust regression rather than removed in the models where robust regression was applied. Because this was an observational, cross-sectional study, randomization and blinding to group allocation were not applicable. No independent external replication sample was available for the older-adult 7T MRI analyses; out-of-sample generalization was evaluated via LOOCV. Multiple-comparison corrections and their test families are specified in each analytical subsection above.

## Acknowledgements

This work was supported by the Deutsche Forschungsgemeinschaft (DFG, German Research Foundation)—Project-ID 425899996—SFB 1436. We are grateful to all participants who took part in the study, to the student research assistants who supported data collection and to the staff of the SFB 1436 Z03 project, the Institute of Cognitive Neurology and Dementia Research (IKND), the German Center for Neurodegenerative Diseases (DZNE) Magdeburg and the 7T MRI facility of the Department of Biomedical Magnetic Resonance, Otto-von-Guericke University Magdeburg, for assistance with testing, blood sampling and scanning. We thank Hartmut Schütze and Renat Jakupov for technical support and Judith Wesenberg for assistance with participant recruitment, Michael Craig for sharing the cognitive mapping paradigm software, and Xenia Grande for providing the associative memory software.

## Author contributions

P.I. and E.D. conceived and designed the study. P.I., L.M.W.W. and S.E. collected the behavioral and MRI data, B.R. contributed to MRI data collection in young adults, and S.E. collected blood samples. S.E., N.B. and B.S.-W. managed plasma sample transfer and logistics, and B.M., J.W. and H.E. quantified the plasma biomarkers. O.S. provided the 7T MRI sequences. D.B. and T.W. provided and advised on the mnemonic discrimination and cognitive mapping paradigms, respectively. P.I. programmed the mnemonic discrimination task, performed quality control of the MRI segmentations with L.M.W.W. and S.E., performed all formal analyses and administered the project. H.M.G. advised on the analyses and their interpretation. P.I. wrote the original draft; H.M.G., B.R., L.M.W.W., N.B., B.S.-W., B.M., D.B., O.S., T.W., R.C., A.M. and E.D. reviewed and edited the manuscript. R.C., A.M. and E.D. supervised the work and acquired funding. All authors approved the submitted manuscript.

## Data availability

The data employed in this study are not publicly available due to data privacy.

## Code availability

All analyses were performed using publicly available software tools as described in detail in the Methods section. The R code used for the statistical analyses is available upon request.

## Competing interests

E.D. and D.B. are co-founders and shareholders of neotiv GmbH. J.W. has received consulting fees from Immungenetics, Noselab and Roboscreen and speaker honoraria from Beijing Yibai Science and Technology, Gloryren, Janssen-Cilag, Lilly, Med Update, Pfizer and Roche; has served on advisory boards for Abbott, Biogen, Boehringer Ingelheim, Lilly, MSD and Roche; and is a co-inventor on patents PCT/EP2011/001724 and PCT/EP2015/052945. All other authors declare no competing interests.

## Funding

This work was supported by Deutsche Forschungsgemeinschaft (DFG, German Research Foundation)—Project-ID 425899996—SFB 1436.

