## Supplementary Material for "Episodic memory and spatial cognition subcomponents differentially relate to medial temporal subregion volumes and p-tau_217_ in old age"

*correspondence: panagiotis.iliopoulos@med.ovgu.de

### Results

#### 3.1 Inter-correlation between the different cognitive measures

To characterize the relationship among our cognitive measures, we computed pairwise Pearson correlations across all baseline participants (Supplementary Table S1, Fig. S1). Object and scene mnemonic discrimination were each strongly correlated with overall mnemonic discrimination (both $r = .79$, $p < .001$), yet only moderately correlated with each other ($r = .25$, $p = .002$). Associative retrieval and cognitive mapping performance (angle error) showed a moderate relationship ($r = -.40$, $p < .001$), indicating that while both tasks draw on medial temporal lobe-dependent processes, they tap into partially dissociable cognitive resources.

**Table S1. Correlation matrix depicting associations between the cognitive measures.**

| Measure 1 | Measure 2 | r | p | $p_{FDR}$ | N |
| --- | --- | --- | --- | --- | --- |
| MD | MD objects | 0.79 | < .001 | < .001 | 154 |
| MD | MD scenes | 0.79 | < .001 | < .001 | 154 |
| Cognitive mapping (error) | Visuospatial memory | -0.52 | < .001 | < .001 | 151 |
| Associative retrieval | Cognitive mapping (error) | -0.40 | < .001 | < .001 | 143 |
| Associative retrieval | Visuospatial memory | 0.38 | < .001 | < .001 | 152 |
| MD | Visuospatial memory | 0.37 | < .001 | < .001 | 153 |
| MD scenes | Visuospatial memory | 0.32 | < .001 | < .001 | 153 |
| MD objects | Visuospatial memory | 0.27 | .001 | .002 | 153 |
| MD objects | MD scenes | 0.25 | .002 | .003 | 154 |
| MD | Associative retrieval | 0.19 | .021 | .032 | 146 |
| MD | Cognitive mapping (error) | -0.18 | .028 | .038 | 144 |
| MD scenes | Associative retrieval | 0.17 | .038 | .048 | 146 |
| MD scenes | Cognitive mapping (error) | -0.17 | .043 | .050 | 144 |
| MD objects | Associative retrieval | 0.13 | .123 | .132 | 146 |
| MD objects | Cognitive mapping (error) | -0.12 | .148 | .148 | 144 |

Pearson correlation coefficients (*r*) for all 15 unique pairs of cognitive measures in older adults, sorted by absolute *r*. *N*, participants with complete data for each pair. *P*, two-sided uncorrected *P* value; *p*FDR, Benjamini–Hochberg false discovery rate-corrected *P* value across all the correlation values. MD, mnemonic discrimination (corrected hit rate) across all trials and separately for object and scene trials;

because MD includes both trial types, its correlations with MD objects and MD scenes are part–whole. Visuospatial memory, mean of immediate and delayed recall on the Taylor Complex Figure Test. Cognitive Mapping, mean angle error (degrees) in the spatial navigation task. Associative retrieval, percentage of correct trials in the object-in-scene task. Higher values indicate better performance for all measures except for cognitive mapping angle error); Task details are given in Methods.

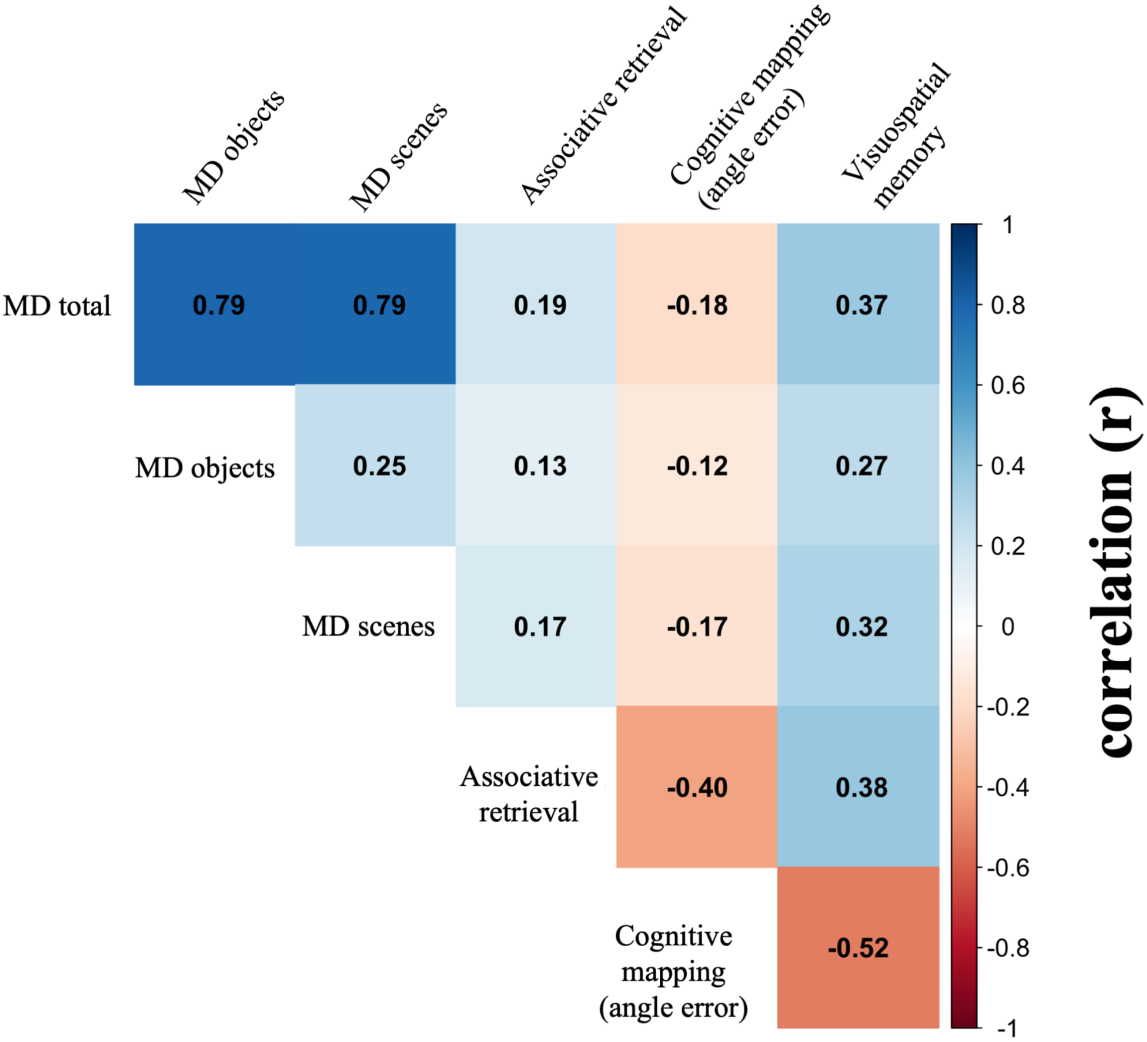

**Figure S1. Cognitive measures show dissociable profiles across episodic memory and spatial cognition components.** Pearson correlation matrix (upper triangle) for the six cognitive measures assessed in older adults at baseline (for task sample sizes, see Table 1; for pairwise $N$, $p$ and $p$FDR values, see Table S1). Correlation coefficients ($r$) are displayed within each cell, with color intensity reflecting the magnitude and direction of the association (blue = positive, red = negative; see color bar). MD total = overall mnemonic discrimination (MD) corrected hit rate (hits minus false alarms across all trials); MD objects/scenes = condition-specific corrected hit rates; Associative retrieval = object-in-scene task retrieval accuracy (% correct); Cognitive mapping = angle error in degrees (lower error indicates better performance); Visuospatial memory = Taylor Complex Figure Test average recall score.

#### 3.2 Volume-behavior associations

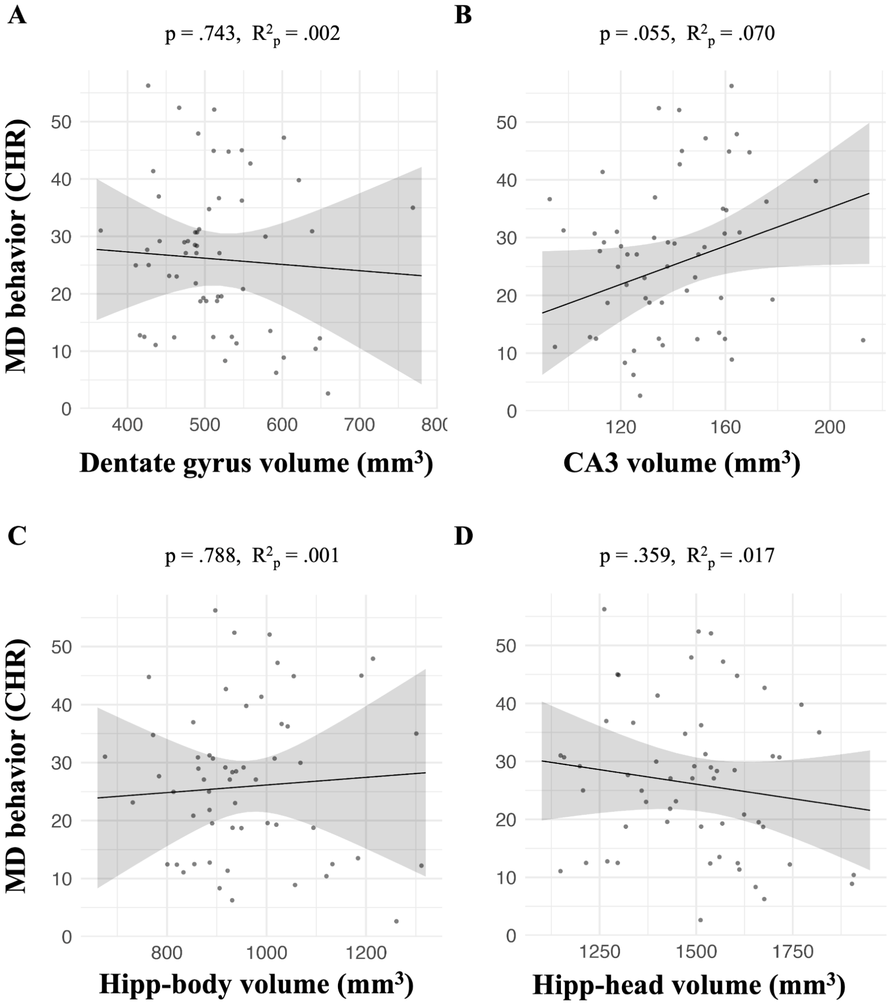

**Figure S2. Dentate gyrus, CA3, hippocampal body and hippocampal head volumes are not significantly associated with mnemonic discrimination.** Robust linear regression of mnemonic discrimination (MD; corrected hit rate, CHR) on the volume of the dentate gyrus (DG; **A**), CA3 **(B)**, hippocampal body **(C)** and hippocampal head **(D)** in older adults ($n = 57$). All models were adjusted for age, sex, total intracranial volume and education. Points are individual participants, solid lines are model-predicted associations and shaded bands are 95% confidence intervals. The $P$ value and partial $R^2$ ($R^2$p) of the volume term are shown above each panel. Tests were two-sided and uncorrected for multiple comparisons. The association for the hippocampal tail is shown in Fig. 2, and the head/body/tail comparison in Fig. 4A. CHR, corrected hit rate; DG, dentate gyrus; MD, mnemonic discrimination.

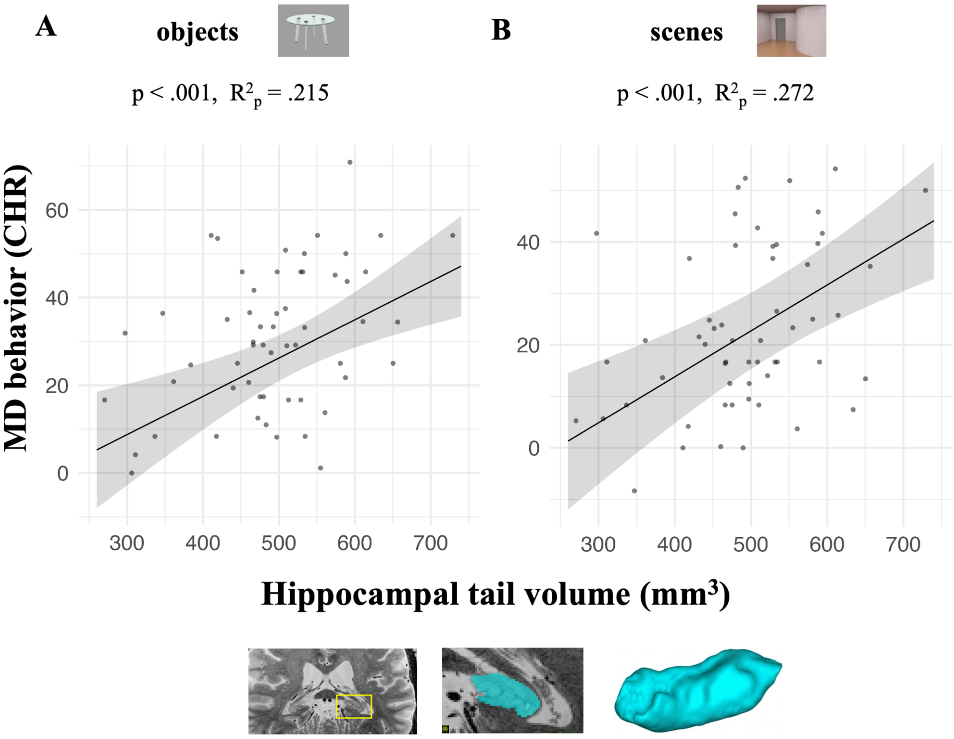

**Figure S3. Hippocampal tail volume is associated with mnemonic discrimination for both object and scene stimuli.** Robust linear regression of mnemonic discrimination (MD; corrected hit rate, CHR) on hippocampal tail volume, shown separately for object (**A**) and scene (**B**) stimuli in older adults ($n = 57$). Models were adjusted for age, sex, total intracranial volume and education. Points are individual participants, solid lines are model-predicted associations and shaded bands are 95% confidence intervals. The *P* value and partial $R^2$ ($R^2p$) of the tail volume term are shown above each panel. Tests were two-sided. The main-text analysis (Fig. 2A) used MD performance pooled across object and scene trials. Insets show the hippocampal tail on a coronal 7T MRI slice (yellow box), its segmentation (cyan) and a 3D rendering.

#### 3.3 Laterality-related

To examine hemispheric asymmetries, we followed up the ROIs with at least one association surviving FDR correction in the primary models (hippocampal tail and entorhinal cortex, ERC; Table 2), including all of their associations significant at the uncorrected level, and modelled left and right volumes first separately and then jointly. In separate models, MD was associated with both right and left tail volume (right: $R^2p = .542$, $p < .001$; left: $R^2p = .259$, $p < .001$; Fig. S4a,b), visuospatial memory with both right and left ERC volume (right: $R^2p = .115$, $p = .012$; left: $R^2p = .082$, $p = .036$; Fig. S4c,d), and cognitive mapping with left ($R^2p = .156$, $p = .003$) but not right ERC volume ($p = .233$; Fig. S4e,f). When both hemispheres were modelled jointly

(Table S2), the tail–MD association was carried by the right tail ($\beta = 0.81$, $p < .001$; left: $\beta = -0.03$, $p = .772$), with a significant hemispheric difference ($\Delta\beta = 0.84$, $F(1, 50) = 12.47$, $p < .001$). Left ERC volume remained associated with cognitive mapping ($\beta = -0.36$, $p = .006$; right: $\beta = 0.00$, $p = .995$), whereas the visuospatial association was shared between hemispheres, with neither reaching significance independently (right: $\beta = 0.32$, $p = .067$; left: $\beta = 0.10$, $p = .395$). For both ERC analyses, hemispheric differences were not significant ($p = .110$ and $p = .394$). Thus, the tail–MD association was right-lateralized, whereas ERC associations showed graded asymmetries: left-predominant for cognitive mapping, and bilateral with a right-sided emphasis for visuospatial memory.

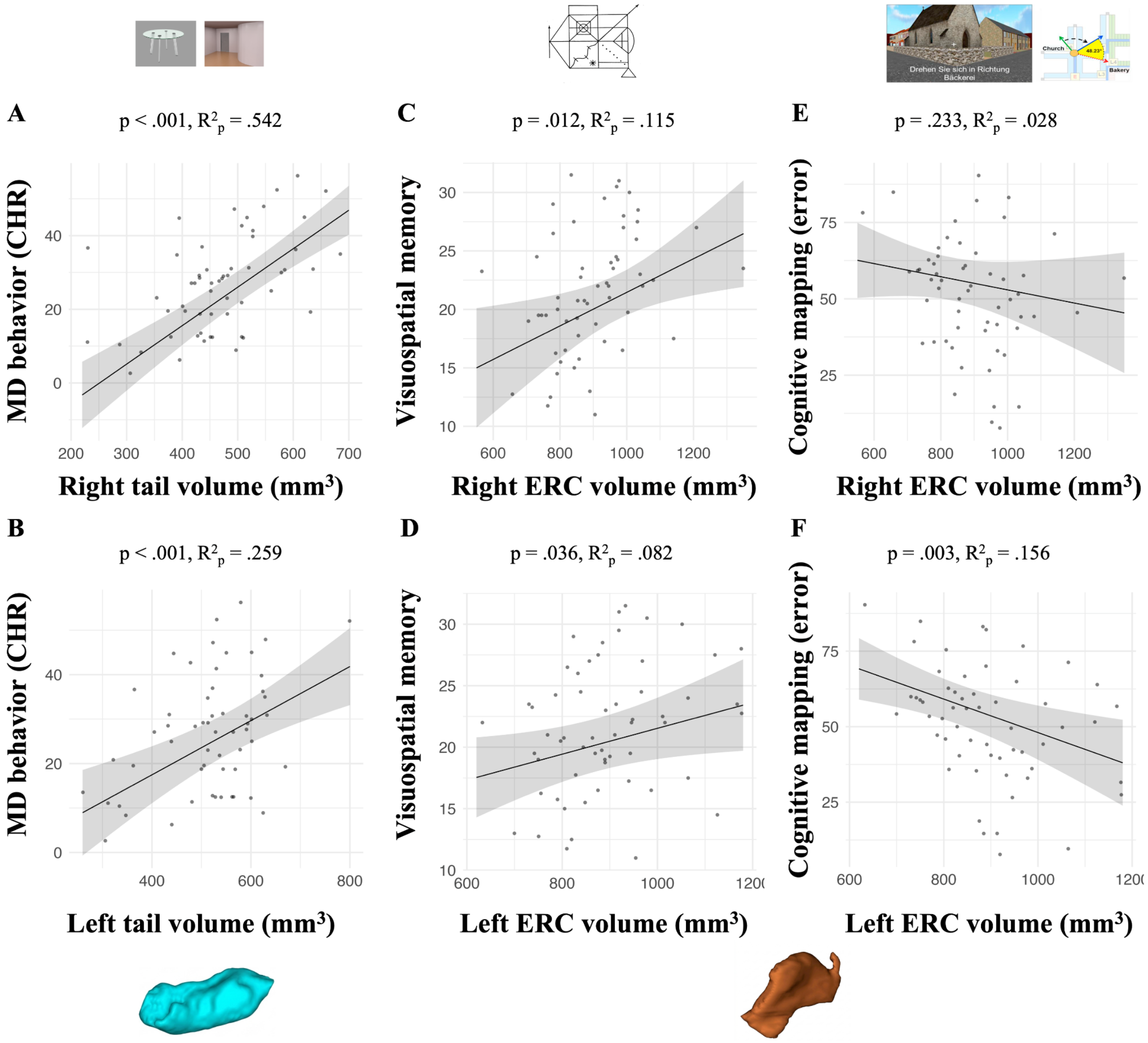

**Figure S4**. **Hemisphere-specific associations between hippocampal tail, entorhinal cortex volume and cognition.** Robust (MM-estimator) regression models relating regional volume to cognitive performance, adjusted for age, sex, total intracranial volume and education. **A**,**B**, Mnemonic discrimination is shown (MD; corrected hit rate, CHR). **C,D** visuospatial memory retrieval performance is shown (taylor figure test). **E**,**F**, Cognitive mapping represents angle error (lower values indicate better performance). Points represent individual participants, black lines indicate model-implied regression estimates and shaded bands denote 95% confidence intervals. Uncorrected two-sided $p$ values and partial $R^2$ ($R^2_p$) are shown above each panel. Formal tests of hemispheric differences are given in Table S2. Icons above each column depict the corresponding behavioural task; renderings below show representative hippocampal tail (cyan) and ERC (orange) segmentations. $n = 57$ (**A**,**B**), 58 (**C**,**D**), 57 (**E**,**F**). CHR, corrected hit rate; ERC, entorhinal cortex; MD, mnemonic discrimination.

**Table S2. Hemisphere-specific associations of hippocampal tail and entorhinal cortex volumes with cognition, with left and right volumes modelled jointly**

| | | | | | **Hemispheric difference** | | |
|---|---|---|---|---|---|---|---|
| **Analysis** | **Hemi** | **β** | **SE** | **p** | **Δβ R-L** | **F** | **p** |
| Tail - MD | Left | -0.03 | 0.11 | .772 | 0.84 | 12.47 | **< .001** |
| | Right | 0.81 | 0.14 | **< .001** | | | |
| ERC - Cognitive mapping | Left | -0.36 | 0.13 | .006 | 0.36 | 2.65 | .110 |
| | Right | 0.00 | 0.14 | .995 | | | |
| ERC - Visuospatial | Left | 0.10 | 0.12 | .395 | 0.22 | 0.74 | .394 |
| | Right | 0.32 | 0.17 | .067 | | | |

Robust (MM) regression models including left and right volumes simultaneously as predictors, adjusted for age, sex, total intracranial volume and years of education, in cognitively unimpaired older adults. Each β reflects the association of one hemisphere with the outcome after adjustment for the contralateral hemisphere and covariates. Hemispheric difference: Δβ, right minus left β; $F$ and $P$ test β-left = β-right ($F(1, 50)$ for MD and cognitive mapping; $F(1, 51)$ for visuospatial recall). All $P$ values are two-sided. β, standardized regression coefficient (volumes and outcomes in SD units); SE, standard error; ERC, entorhinal cortex; MD, mnemonic discrimination (corrected hit rate; $n = 57$); cognitive mapping, mean angle error in degrees (lower values indicate better performance; $n = 57$); visuospatial, Taylor Complex Figure recall ($n = 58$).

#### 3.4. MTL areas contribution to cognition and regions volume-behavior dissociation

**Table S3. Relative importance of MTL subregion volumes for cognition using dominance analysis**

| DV | Region | $R^2$ LMG | Share of $R^2$ regions | CI - | CI + | $R^2$ total | $R^2$ regions |
| --- | --- | --- | --- | --- | --- | --- | --- |
| MD | Tail | .270 | 0.788 | 0.081 | 0.440 | .358 | .343 |
| | ERC | .003 | 0.009 | 0.001 | 0.083 | | |
| | CA1 | .011 | 0.033 | 0.002 | 0.091 | | |
| | CA3 | .043 | 0.124 | 0.004 | 0.155 | | |
| | DG | .007 | 0.020 | 0.002 | 0.088 | | |
| | Sub | .009 | 0.026 | 0.002 | 0.077 | | |
| Visuospatial Memory | Tail | .008 | 0.056 | 0.001 | 0.085 | .285 | .144 |
| | ERC | .076 | 0.532 | 0.007 | 0.192 | | |
| | CA1 | .006 | 0.040 | 0.002 | 0.064 | | |
| | CA3 | .018 | 0.125 | 0.002 | 0.110 | | |
| | DG | .020 | 0.141 | 0.003 | 0.133 | | |
| | Sub | .015 | 0.106 | 0.003 | 0.094 | | |
| Cognitive Mapping (error) | Tail | .005 | 0.029 | 0.001 | 0.090 | .358 | .176 |
| | ERC | .062 | 0.353 | 0.004 | 0.180 | | |
| | CA1 | .015 | 0.086 | 0.002 | 0.106 | | |
| | CA3 | .070 | 0.400 | 0.003 | 0.227 | | |
| | DG | .014 | 0.077 | 0.003 | 0.079 | | |
| | Sub | .010 | 0.055 | 0.002 | 0.079 | | |
| Associative Retrieval | Tail | .052 | 0.296 | 0.002 | 0.176 | .189 | .177 |
| | ERC | .030 | 0.170 | 0.002 | 0.149 | | |

| | | | | | |
| --- | --- | --- | --- | --- | --- |
| | CA1 | .027 | 0.152 | 0.002 | 0.162 |
| | CA3 | .018 | 0.101 | 0.002 | 0.132 |
| | DG | .034 | 0.195 | 0.003 | 0.150 |
| | Sub | .015 | 0.086 | 0.003 | 0.112 |

Descriptive dominance analysis (Lindeman–Merenda–Gold, LMG) of six bilateral MTL region volumes for each cognitive outcome. LMG weights were computed for the regions only, with age, sex, years of education and total intracranial volume entered first in every model. $R^2$LMG is each region’s share of outcome variance, averaged over all orders of region entry; weights indicate the magnitude, not the direction, of association. Share of $R^2$regions = $R^2$LMG / $R^2$regions, where $R^2$regions is the variance explained by the six regions beyond the covariates ($R^2$covariates = $R^2$total − $R^2$regions). 95% CIs are bootstrap percentile intervals (5,000 resamples); because weights cannot be negative, CIs do not test difference from zero. Outcomes: mnemonic discrimination (MD; corrected hit rate), visuospatial memory (Taylor Complex Figure recall), cognitive mapping (angle error) and associative retrieval (object-in-scene, % correct). n = 57 (MD), 58 (visuospatial memory), 57 (cognitive mapping), and 55 (associative retrieval). CA, cornu ammonis; DG, dentate gyrus; ERC, entorhinal cortex; MTL, medial temporal lobe; Sub, subiculum.

**Table S4. Tail vs ERC: region × volume × cognitive component interaction Omnibus: Wald $F(2,57) = 5.87$, $p = .005$**

| | Contrast | $\Delta\beta$ | SE | t | p | $p_{FDR}$ |
|---|---|---|---|---|---|---|
| ***Interaction Contrasts*** | | | | | | |
| Tail vs ERC | MD − Visuo | 0.82 | 0.25 | 3.25 | .002 | .006 |
| | MD − Cogn map | 0.80 | 0.26 | 3.03 | .004 | .006 |
| | Visuo − Cogn map | -0.02 | 0.20 | -0.10 | .917 | .917 |
| ***Within component*** | | | | | | |
| MD | Tail − ERC | 0.56 | 0.19 | 2.99 | .004 | - |
| Visuo | | -0.26 | 0.17 | -1.55 | .127 | - |
| Cogn map | | -0.24 | 0.17 | -1.40 | .167 | - |

The omnibus test evaluates the joint null hypothesis that both region × volume × component coefficients equal zero. Interaction contrasts test whether the difference between two components’ slopes differs between tail and ERC (difference of differences); region differences test whether tail and ERC slopes differ within a component. Behavioural scores were z-scored within component (higher = better; cognitive mapping angle error is sign-reversed), and volumes were z-scored within region, so $\Delta\beta$ is in standardized slope units. Models were adjusted for age, sex, total intracranial volume and years of education, with standard errors clustered by participant ($df = 57$; $n = 58$ unique participants, 57 MD, 58 Visuo, 57 Cogn map). *p*-FDR: Benjamini–Hochberg across the three interaction contrasts. ERC = entorhinal cortex; MD = mnemonic discrimination; Cogn map = cognitive mapping; Visuo = visuospatial memory.

**Table S5. Within-region profiles: volume–behaviour slopes and component contrasts**

| Region | component/ contrast | $\beta$ /$\Delta\beta$ | SE | 95% CI | t | p | $p_{FDR}$ |
|---|---|---|---|---|---|---|---|
| ***slopes*** | | | | | | | |
| Tail | MD | 0.52 | 0.13 | 0.26, 0.77 | 4.01 | <.001 | - |
| | Visuo | 0.07 | 0.13 | −0.18, 0.33 | 0.59 | .557 | - |
| | Cogn map | 0.06 | 0.14 | −0.22, 0.34 | 0.42 | .673 | - |
| ERC | MD | -0.04 | 0.14 | −0.32, 0.23 | -0.32 | .749 | - |
| | Visuo | 0.33 | 0.11 | 0.12, 0.55 | 3.14 | .003 | - |
| | Cogn map | 0.30 | 0.12 | 0.06, 0.53 | 2.56 | .013 | - |
| ***components*** | | | | | | | |
| Tail | MD − Visuo | 0.44 | 0.19 | - | 2.31 | .024 | .039 |
| | MD − Cogn map | 0.46 | 0.20 | - | 2.29 | .026 | .039 |
| | Visuo − Cogn map | 0.02 | 0.14 | - | 0.11 | .909 | .909 |
| ERC | MD − Visuo | -0.38 | 0.14 | - | -2.77 | .007 | .022 |
| | MD − Cogn map | -0.34 | 0.15 | - | -2.34 | .023 | .034 |
| | Visuo − Cogn map | 0.04 | 0.13 | - | 0.28 | .780 | .780 |

Slopes ($\beta$) are the change in performance (s.d.) per s.d. of regional volume, and component contrasts ($\Delta\beta$) are differences between two components’ slopes within a region, all estimated from the model in Table S4. Two-sided *t*-tests, df = 57 (n = 58 unique participants, 57–58 per component), standard errors clustered by participant. Slope CIs and *p*-values are unadjusted; *p*-FDR for component contrasts is Benjamini–Hochberg within each region (three contrasts). ERC = entorhinal cortex; MD = mnemonic discrimination; Cogn map = cognitive mapping; Visuo = visuospatial memory. (n=58, 57–58 per component)

**Table S6. Region × volume interaction for MD across hippocampal head, body and tail: omnibus test (Wald $F(2, 56) = 7.25$, $P = 0.002$) and pairwise region contrasts**

| Contrast | $\Delta\beta$ | SE | df | t | p | $p_{FDR}$ |
|---|---|---|---|---|---|---|
| Tail − Head | 0.67 | 0.18 | 56 | 3.66 | < .001 | .002 |
| Tail − Body | 0.53 | 0.19 | | 2.73 | .008 | .013 |
| Head − Body | -0.14 | 0.19 | | -0.76 | .452 | .452 |

*Note.* The omnibus test is a cluster-robust Wald test of the joint null hypothesis that the volume–mnemonic discrimination slope is equal across hippocampal head, body and tail. $\Delta\beta$ is the difference between the standardized slopes of two regions. Behavioural scores were z-scored so that higher values indicate better performance; volumes were z-scored within region. The model was adjusted for age, sex, total intracranial volume and years of education, with cluster-robust standard errors (clustered by participant). n = 57; two-sided t-tests have 56 degrees of freedom. P values were Benjamini–Hochberg FDR-corrected across the three contrasts. MD = mnemonic discrimination. $n = 57$

#### 3.5 Out-of-sample prediction of cognition from MTL volumes

Using leave-one-out cross-validation (LOOCV) in older adults, we quantified the gain in out-of-sample prediction from adding each region to a covariate-only model ($\Delta R^2_{pred}$; Table S7). Tail volume improved prediction of MD ($\Delta R^2_{pred} = 0.29$; $R^2_{pred} = 0.10$ with tail volume vs. $R^2_{pred} = -0.19$ for the covariate-only model, which predicted worse than the sample mean), whereas whole-hippocampus and head–body volumes performed poorly ($\Delta R^2_{pred} = -0.04$). This is consistent with the tail signal being obscured when combined with the larger head and body. Bilateral ERC volume improved prediction of visuospatial memory ($\Delta R^2_{pred} = 0.08$) and, more modestly, cognitive mapping ($\Delta R^2_{pred} = 0.04$). For cognitive mapping, the gain was larger for left ERC volume alone ($\Delta R^2pred = 0.09$; right ERC: $-0.02$), in line with the hemisphere-specific models (Fig. S4E-F). In contrast, ERC volume did not improve prediction of MD, nor did tail volume improve prediction of visuospatial memory or cognitive mapping (all $\Delta R^2pred \leq -0.03$; Table S7), mirroring the region × component dissociation between tail and ERC. Thus, the associations generalized to held-out participants, most strongly for tail–MD, and retained their pattern of component specificity.

**Table S7. Cross-validation out-of-sample prediction of cognition from MTL volumes**

| component | ROI | N | $\Delta R^2_{pred}$ | $R^2_{pred}$ | $R^2_{pred}$ (covs) |
|---|---|---|---|---|---|
| Mnemonic discrimination | **Tail** | 57 | 0.29 | 0.10 | -0.19 |
| | Head/body | | -0.04 | -0.23 | -0.19 |
| | Hippocampus (whole) | | -0.04 | -0.24 | -0.19 |
| | ERC | | -0.06 | -0.25 | -0.19 |
| Visuospatial | Tail | 58 | -0.03 | -0.05 | -0.01 |
| | **ERC** | | 0.08 | 0.07 | -0.01 |
| Cognitive mapping | Tail | 57 | -0.06 | -0.04 | 0.01 |
| | **ERC** | | 0.04 | 0.05 | 0.01 |
| ***ERC Laterality*** | | | | | |
| Visuospatial | ERC left | 58 | 0.03 | 0.02 | -0.01 |
| | ERC right | | 0.06 | 0.05 | -0.01 |
| Cognitive mapping | ERC left | 57 | 0.09 | 0.10 | 0.01 |
| | ERC right | | -0.02 | -0.01 | 0.01 |

*Note.* Leave-one-out cross-validation (LOOCV) of ordinary least squares (OLS) models with age, sex, total intracranial volume and years of education as covariates (covs). $\Delta R^2pred = R^2pred$ (full model) − $R^2pred$ (covariates only), i.e. the out-of-sample gain from adding the region of interest (ROI). $R^2pred = 1 - PRESS / SS\_total$, where PRESS is the sum of squared LOOCV prediction errors and SS_total the total sum of squares; negative values indicate prediction worse than the sample mean. ERC, entorhinal cortex (bilateral unless stated otherwise). Bold indicates the primary ROI associated with each component in the robust regression analyses (Table 2), on which inference is based; LOOCV estimates are descriptive. N varies slightly between components due to complete-case selection.

##### 3.6.1 Structure-cognition associations in young adults

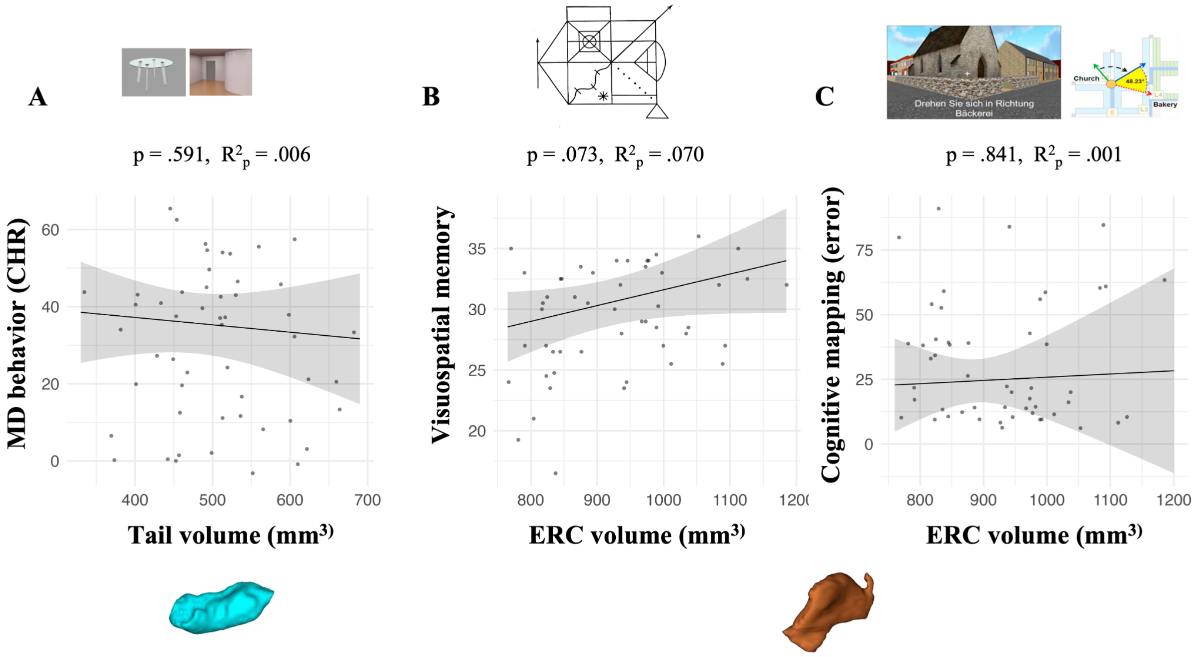

**Figure S5. Structure–cognition associations observed in older adults are not significant in young adults.** Scatter plots showing the three primary structure–cognition associations from older adults tested in young adults: **(A)** bilateral hippocampal tail volume and mnemonic discrimination (MD; corrected hit rate, CHR; $n = 52$), **(B)** bilateral entorhinal cortex (ERC) volume and visuospatial memory ($n = 50$), and **(C)** bilateral ERC volume and cognitive mapping, measured as angle error (higher values indicate worse performance; $n = 51$). Lines show robust linear regression estimates (MM-estimator; adjusted for age, sex, and total intracranial volume), shaded bands indicate 95% confidence intervals, and points represent individual participants. Uncorrected, two-sided $p$-values and partial $R^2$ ($R^2_p$) for the volume predictor are shown above each panel. CHR, corrected hit rate; ERC, entorhinal cortex; MD, mnemonic discrimination.

##### 3.6.2 Age-group differences in the medial temporal lobe subregions volume

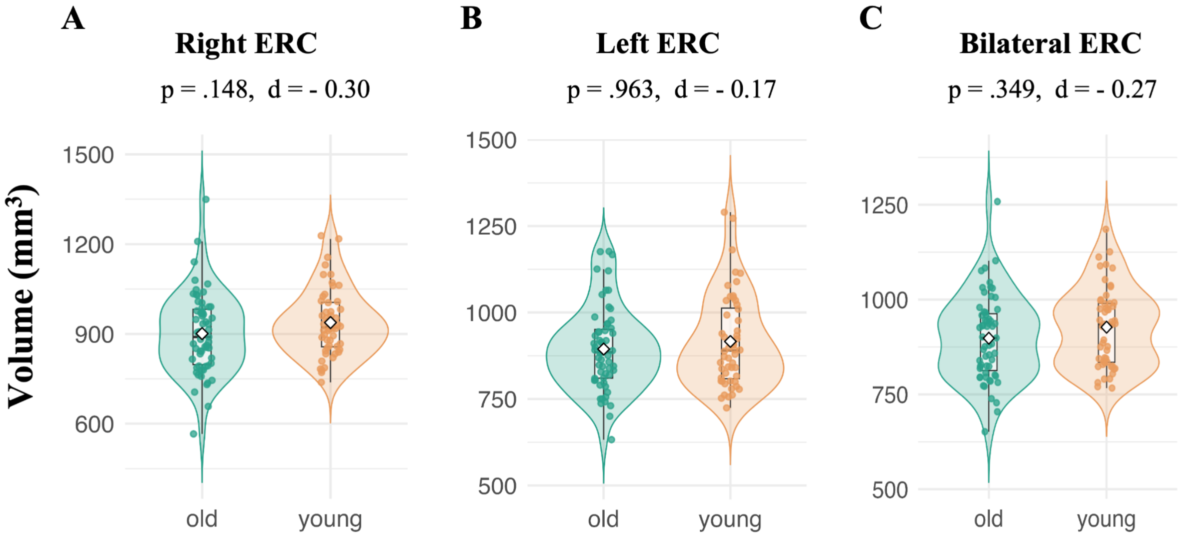

**Figure S6. Entorhinal cortex volume does not differ between older and young adults at the group level.** Violin plots showing regional volumes in older adults (green, $n = 59$) and young adults (orange, $n = 52$) for **(A)** right entorhinal cortex (ERC), **(B)** left ERC, and **(C)** bilateral ERC (mean of left and right hemispheres). Points represent individual participants, violins show the kernel density distributions, white-outlined diamonds mark group means, and embedded box plots show the median (center line), interquartile range (25th–75th percentiles; box limits), and whiskers extending to the most extreme observations within 1.5× the interquartile range. Group differences were assessed using uncorrected, two-sided robust linear models (MM-estimator) adjusted for sex and total intracranial volume; Cohen’s $d$ (older minus young) was computed on unadjusted raw volumes and is shown above each panel. ERC, entorhinal cortex.

##### 3.7.1 Association of plasma biomarkers with entorhinal cortex volume

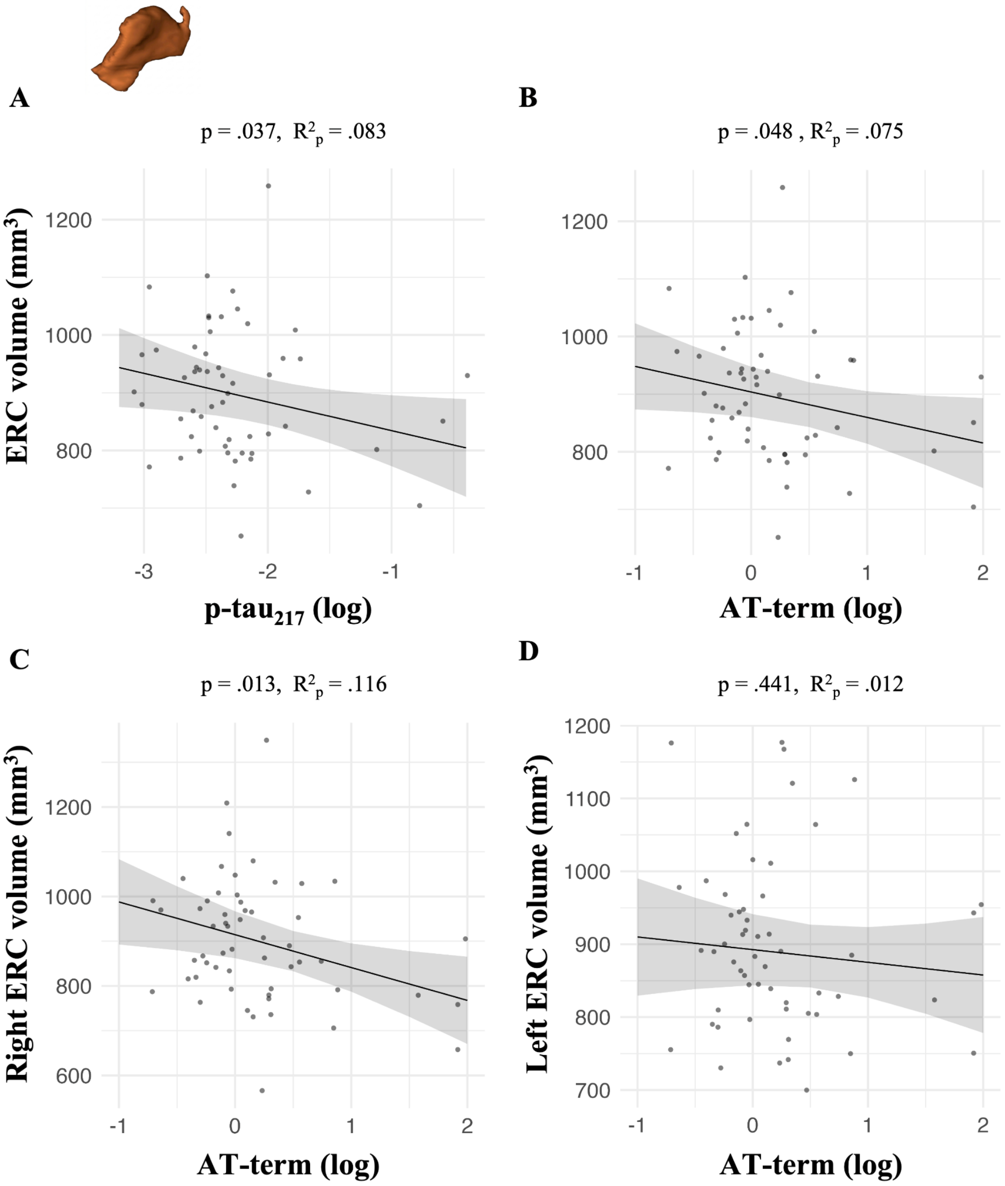

**Figure S7. Association of biomarkers p-tau$_{217}$ and the AT-term with entorhinal cortex volume.** **A,B,** Robust linear regression of bilateral entorhinal cortex (ERC) volume on log-transformed plasma p-tau$_{217}$ (**A**) or log-transformed AT-term (**B**). The AT-term is a composite plasma marker of amyloid and tau pathology, calculated as $1/A\beta_{42/40} \times \text{p-tau}_{217}$. **C, D,** Robust linear regression of right (**C**) and left (**D**) ERC volume on log-transformed AT-term. All models were adjusted for age, sex and total intracranial volume ($n = 56$). Points are individual participants, solid lines are model-predicted associations and shaded bands are 95% confidence intervals. The *P* value and partial $R^2$ ($R^2$p) of the biomarker term are shown above each panel. Tests were two-sided and uncorrected for multiple comparisons. The y-axis scale differs between panels. The 3D rendering shows the ERC. The corresponding p-tau217 analyses for right and left ERC are in Fig. 5a,b. ERC, entorhinal cortex; $\text{p-tau}_{217}$, plasma phosphorylated tau217; Aβ, amyloid-β.

**Table S8. $\text{p-tau}_{217}$ and composite AT-term are associated with right entorhinal cortex but not hippocampal tail volume**

| Predictor | ROI volume | b | SE | t | $R2_p$ | p | $p_{FDR}$ |
|---|---|---|---|---|---|---|---|
| $\text{p-tau}_{217}$ | L ERC | -15.10 | 24.86 | -0.61 | .007 | .546 | .546 |
| | R ERC | -86.65 | 30.48 | -2.84 | .137 | **.006** | **.019** |
| | Tail | 26.86 | 34.70 | 0.77 | .012 | .443 | .546 |
| AT Term | L ERC | -17.38 | 22.39 | -0.78 | .012 | .441 | .629 |
| | R ERC | -73.37 | 28.36 | -2.59 | .116 | **.013** | **.038** |
| | Tail | 16.38 | 33.67 | 0.49 | .005 | .629 | .629 |

Each row is a separate robust linear regression with the volume of the region of interest (ROI; $mm^3$) as the dependent variable and log-transformed plasma p-tau217 or log-transformed AT-term ($1/A\beta_{42/40} \times \text{p-tau}_{217}$) as the predictor ($n = 56$). All models were adjusted for age, sex and total intracranial volume. *b*, unstandardized regression coefficient ($mm^3$ per unit increase in the log-transformed biomarker); SE, standard error of *b*; *t*, *t*-statistic of the biomarker term; $pR^2$, partial $R^2$ of the biomarker term; *p*, two-sided uncorrected *P* value; *p*-FDR, *P* value corrected for false discovery rate (Benjamini–Hochberg) across the three ROIs within each predictor. Values in bold indicate $p < .05$ and $p\text{-FDR} < .05$. L ERC, left entorhinal cortex; R ERC, right entorhinal cortex; Tail, hippocampal tail; AT-term, composite plasma marker of amyloid and tau pathology; Aβ, amyloid-β.

##### 3.7.2 Association of plasma biomarkers with cognition

**Table S9. p-tau$_{217}$ × cognitive component interaction model results**

| Section | Term | β | SE | stat | p |
|---|---|---|---|---|---|
| **Omnibus** | p-tau217 × component | - | - | F = 3.87 | **.011** |
| **Per-component slopes** | MD | 0.08 | 0.09 | 0.88 | .379 |
| | Visuospatial memory | -0.20 | 0.09 | -2.12 | **.036** |
| | Cognitive mapping | -0.09 | 0.06 | -1.47 | .143 |
| | Associative memory | -0.10 | 0.09 | -1.14 | .255 |
| **Planned contrasts** | Visuospatial vs MD | -0.28 | 0.08 | -3.40 | **< .001** |
| | Visuospatial vs Cogn map | -0.10 | 0.08 | -1.21 | .230 |
| | Cogn map vs MD | -0.18 | 0.10 | -1.77 | .080 |

Linear model of z-scored cognitive performance with log-transformed plasma p-tau$_{217}$, cognitive component and their interaction, adjusted for age, sex and years of education, with standard errors clustered by participant (see Methods; n = 129-138). β, standardized slope (s.d. change in performance per 1-s.d. higher log p-tau$_{217}$; slope rows) or difference between standardized slopes (contrast rows). Statistic, cluster-robust Wald $F$ (omnibus; d.f. = 3, 137) or $t$ (d.f. = 137). $P$ values are two-sided and unadjusted. Cognitive mapping (angular pointing error) was sign-reversed so that higher scores denote better performance for all measures; negative β therefore indicates poorer performance with higher p-tau$_{217}$. Slopes test each association against zero; contrasts test whether slopes differ between components. MD = mnemonic discrimination; Cogn map = cognitive mapping, SE = standard error. s.d = standard deviation.

#### 3.8 Mediation analysis: p-tau$_{217}$ - ERC - visuospatial memory

**Table S10.** Mediation analysis examining the indirect effect of plasma p-tau$_{217}$ on visuospatial memory via the right ERC volume

| Effect | Estimate | 95 % CI |
|---|---|---|
| ACME (Indirect Effect) | -0.094 | **[-0.326, -0.013]** |
| ADE (Direct Effect) | -0.135 | [-0.468, 0.240] |
| Total Effect | -0.229 | [-0.545, 0.110] |

Values represent standardized estimates expressed as SD difference in visuospatial memory per 1-SD higher log-transformed plasma p-tau217, with 95% BCa confidence intervals from 20,000 nonparametric bootstrap resamples. ACME, average causal mediation effect (indirect effect, p-tau217 → right ERC → memory); ADE, average direct effect (p-tau217 → memory, holding ERC volume constant); Total effect = ACME + ADE. The model (n = 55) controls for age, sex, total intracranial volume and education; mediation is statistically significant when the 95% BCa confidence interval excludes zero.

#### 3.9 Structure-cognition associations and their attenuation by p-tau$_{217}$

**Table S11**. Associations between medial temporal lobe regional volume and cognitive measures, with and without p-tau$_{217}$ as a covariate.

| Association | N | $\beta$ without | $\beta$ with | Attenuation (%) | p without | p with | $BF_{01}$ |
|---|---|---|---|---|---|---|---|
| **Tail – MD** | | | | | | | |
| Tail (bilateral) | 54 | 0.67 | 0.67 | -0.11 | <.001 | <.001 | 2.94 |
| Tail right | 54 | 0.76 | 0.76 | 0.26 | <.001 | <.001 | 3.35 |
| Tail left | 54 | 0.51 | 0.51 | -0.29 | <.001 | <.001 | 2.24 |
| **ERC – Visuospatial** | | | | | | | |
| ERC (bilateral) | 55 | 0.40 | 0.36 | 10.41 | .004 | .007 | 1.37 |
| ERC right | 55 | 0.37 | 0.33 | 13.01 | .014 | .048 | 1.46 |
| ERC left | 55 | 0.29 | 0.28 | 4.25 | .014 | .015 | 0.93 |
| **ERC– Cogn map** | | | | | | | |
| ERC (bilateral) | 54 | -0.33 | -0.32 | 2.98 | .028 | .030 | 2.29 |
| ERC right | 54 | -0.19 | -0.17 | 8.86 | .162 | .212 | 2.05 |
| ERC left | 54 | -0.36 | -0.35 | 0.90 | .003 | .003 | 2.15 |

$\beta$, standardized regression coefficient (robust MM-regression) of regional volume for the cognitive measure, adjusted for age, sex, total intracranial volume and years of education, without and with log-transformed plasma p-tau$_{217}$ as an additional covariate; both models were fitted in the same participants. Attenuation (%) = ($\beta$ without − $\beta$ with)/$\beta$ without × 100; positive values indicate a reduction and negative values an increase in the magnitude of $\beta$; *P*, two-sided *P* value of the volume term. $BF_{01}$, Bayes factor for the model without p-tau217 relative to the model with p-tau$_{217}$, from Bayesian linear regression with default priors; values > 1 favour the model without p-tau$_{217.}$ Cognitive mapping was measured as angular error (higher values indicate worse performance). *N*, participants with complete data for all variables. ERC, entorhinal cortex; MD, mnemonic discrimination. Cogn map = cognitive mapping.

#### 3.10 Education as moderator for structure-cognition and biomarker associations

**Table S12. Moderation of MTL-cognition and $ptau_{217}$-ERC associations by education**

| Model | Interaction | b | t | SE | p | $p_{FDR}$ | $R^2_p$ |
|---|---|---|---|---|---|---|---|
| **Structure–cognition** | | | | | | | |
| Tail → MD | vol × educ | 0.019 | 5.26 | 0.004 | <.001 | <.001 | .357 |
| ERC → Visuospatial | | 0.006 | 2.80 | 0.002 | .007 | .011 | .133 |
| ERC → Cogn map | | -0.008 | -0.73 | 0.011 | .468 | .468 | .011 |
| **Biomarker–structure** | | | | | | | |
| $p\text{-}tau_{217}$ → R ERC | $p\text{-}tau_{217}$ × educ | -0.197 | -0.01 | 16.73 | .991 | .991 | .000 |
| $p\text{-}tau_{217}$ → ERC | | -4.835 | -0.47 | 10.39 | .644 | .991 | .004 |

Each row is a separate robust regression (MM-estimator) of the outcome on the predictor, education (years) and their interaction, adjusted for age, sex and total intracranial volume; the table shows the interaction term. Structure–cognition models: bilateral regional volume ($mm^3$) predicting mnemonic discrimination (MD; corrected hit rate), visuospatial memory (Taylor Complex Figure recall) or cognitive mapping (angular error; higher values indicate worse performance). Biomarker–structure models: log-transformed plasma p-tau217 predicting right or bilateral ERC volume ($mm^3$). Predictors and education were mean-centred. b, unstandardized interaction coefficient (change in slope per year of education); *P*, two-sided, uncorrected; *P*-FDR, Benjamini–Hochberg-corrected within the structure–cognition (three tests) and biomarker–structure (two tests) families; $R^2p$, partial $R^2$ of the interaction term. n = 57 (tail–MD), 58 (ERC–visuospatial memory), 57 (ERC–Cogn map) and 56 ($p\text{-}tau_{217}$–ERC). ERC, entorhinal cortex; R, right. Cogn map = cognitive mapping.
